# Disintegrated eIF3 boosts GADD34 and CreP expression blunting stress-induced ATF4 upregulation via reduced basal levels of eIF2α phosphorylation

**DOI:** 10.64898/2026.12.08.772189

**Authors:** Klára Frišová, Anna Herrmannová, Jan Jelínek, Radmila Centnerová, Srinjoyee Pawar, Leoš Shivaya Valášek

## Abstract

From time to time, proliferating cells inevitably face stress that triggers stress-responsive signaling pathways. The effectiveness of any signaling pathway depends on its immediate activation, precise execution, and reversibility. Here, we revealed that the intact core of the 12-subunit multifunctional translation initiation factor eIF3 is essential for the rapid onset of the integrated stress response (ISR). The ISR is triggered by a family of kinases that phosphorylate eIF2α, which leads to general translational shutdown. However, transcript-specific translation of stress-adaptative genes, such as the master ISR regulator ATF4, is conversely activated. Disintegration of the eIF3 core, consisting of eIF3a, b, g and i subunits, unexpectedly boosts expression of eIF2α-specific PP1 phosphatase subunits GADD34 and CreP, whose unleashed activity under non-stress conditions severely attenuates stress-induced phosphorylation of eIF2α and, consequently, the ATF4 upregulation. Given that eIF3 dysfunction has been linked to numerous pathologies, our results suggest that eIF3-deficient cells fail to activate stress-protective programs.

---

Properly executed translation initiation ensures cellular homeostasis under proliferation-favorable conditions. One of the central roles in this process is played by the trimeric initiator eukaryotic initiation factor 2 (eIF2). It can exist in two states. The active state, which cycles between the GTP-bound form ready for initiation and the GDP-bound form after initiation has occurred^1^. The exchange of GDP for GTP is ensured by its guanine nucleotide exchange factor (GEF), eIF2B. In the inactive state, the α subunit of eIF2 is phosphorylated at Ser51 (p-eIF2), which blocks the eIF2B-mediated exchange and inhibits general translation initiation. The active, GTP-bound form of eIF2 binds to methionyl-tRNA (Met-tRNA_i_^Met^), thereby forming a ternary complex (eIF2-TC), which associates with the small ribosomal subunit (40S) in a reaction facilitated by other eIFs, including the multisubunit complex eIF3 as reviewed previously^2–5^. After mRNA recruitment, thus assembled pre-initiation complex scans its 5’ leader in a search for the optimal translation initiation site TIS (usually AUG). The TIS selection triggers subunit joining and the resulting 80S initiation complex is thereby committed for elongation.

When cells are exposed to stress, an altered mode of translation initiation is crucial for swift adaptation to stress and either to a subsequent recovery or to the execution of responses leading to programmed cell death^1,6,7^. One of the pathways dedicated to reprogramming translation initiation under conditions of various cellular stresses is called the integrated stress response (ISR) and paradoxically ensures both opposing outcomes in cells: survival or apoptosis^8–12^. The induction of the ISR converges on phosphorylation of eIF2α by a family of four stress-responsive kinases, GCN2, PERK, PKR, and HRI, which render eIF2 inactive. While this effect halts overall translation, selective translation of proteins required for stress adaptation is activated instead. Among them is the bZIP transcription factor ATF4 that, as the master regulator of ISR, triggers this activation cascade. ATF4 translation is regulated by a combination of delayed translation reinitiation and ribosome queuing^1,6,7,13–15^. In essence, the 5′ leader of the *ATF4* mRNA harbors a start-stop element, a semi-stable stem loop (SL3), and two upstream translons (uTranslon1 and uTranslon2; formerly known as upstream open reading frames uORF1 and uORF2). Note, that translon is a general term for translated regions^16^. While the start-stop is generally an inhibitory element^17^ and SL3 promotes ribosome queuing^14^, uTranslon1 allows efficient reinitiation after its translation. Under non-stress conditions; i.e. with replete eIF2-TC, the combined action of uTranslon1, SL3 and uTranslon2 directs ribosomes that have just resumed scanning after translation of uTranslon1 to subsequently translate uTranslon2. Since uTranslon2 overlaps with the main *ATF4* translon outside the reading frame, ATF4 protein synthesis is repressed. Upon stress, however, reduced levels of the eIF2-TC alter the interplay among uTranslon1, SL3 and uTranslon2 and make the ribosomes bypass uTranslon2. This enables rapid ATF4 translational upregulation to channel the pro-survival response.

Interestingly, while ISR activates a protective gene program, it coincides with expression of pro-apoptotic genes. Therefore, the delicate balance between these gene expression programs is critical for the cell’s decision to adapt or perish^11,18,19^. Not surprisingly, for example a long-term ER stress is associated with numerous diseases including diabetes, autoimmunity, neurodegenerative disorders, and cancer^20,21^.

The effectiveness of any signaling pathway depends on its immediate activation, accurate execution, as well as on its reversibility. Beginning from the end, termination of the ISR pathway requires relieving eIF2B from the p-eIF2 inhibition. p-eIF2α is dephosphorylated by the phosphatase PP1, whose substrate specificity is determined by two eIF2α-specific targeting subunits: CreP (*PPP1R15B*), which is constitutively expressed, or GADD34 (*PPP1R15A*), whose expression is stimulated by ATF4 during ISR to promote cellular recovery from stress^22,23^. A recent reconstitution study of the CreP-eIF2-eIF2B complex has revealed that CreP binds to p-eIF2 in complex with eIF2B in a specific way to facilitate dephosphorylation of otherwise dephosphorylation-incompetent p-eIF2^24^.

With regard to the accurate execution and importance of initiation factors, several studies have pointed to the direct involvement of the multifunctional eIF3 complex in the ISR progression^25–27^, particularly during its chronic phase. For example, eIF3d was proposed to promote a pro-survival response during chronic ISR via transcript-specific translation, perhaps through the direct recruitment of specific mRNAs to pre-initiation complexes under conditions where the cap-binding factor eIF4E is inactivated^28–30^. However, when it comes to the requirements for the timely launch of ISR, with the exception of eIF2α phosphorylation, we are still largely in uncharted territory.

eIF3 is composed of 12 unique subunits that assemble into the holocomplex in a coordinated, modular fashion (Fig. 1a)^31–35^. eIF3 has been shown to facilitate numerous steps of global and mRNA-specific translation throughout the entire translation cycle^3,36^. Since there is an increasing number of reports proposing the direct involvement of eIF3 in the regulation of translation of selected mRNAs under various conditions^28,37–50^, our long-term objective has been to understand the functional contributions of individual eIF3 subunits to this transcript-specific translation regulation. We began by analyzing siRNA-mediated knockdowns (KDs) of the eIF3e and eIF3d subunits forming the “right hand” of the eIF3 holocomplex (Fig. 1a) and demonstrated their importance for expression of ribosomal proteins and key components of the MAPK signaling pathway^51^.

**Fig. 1.**
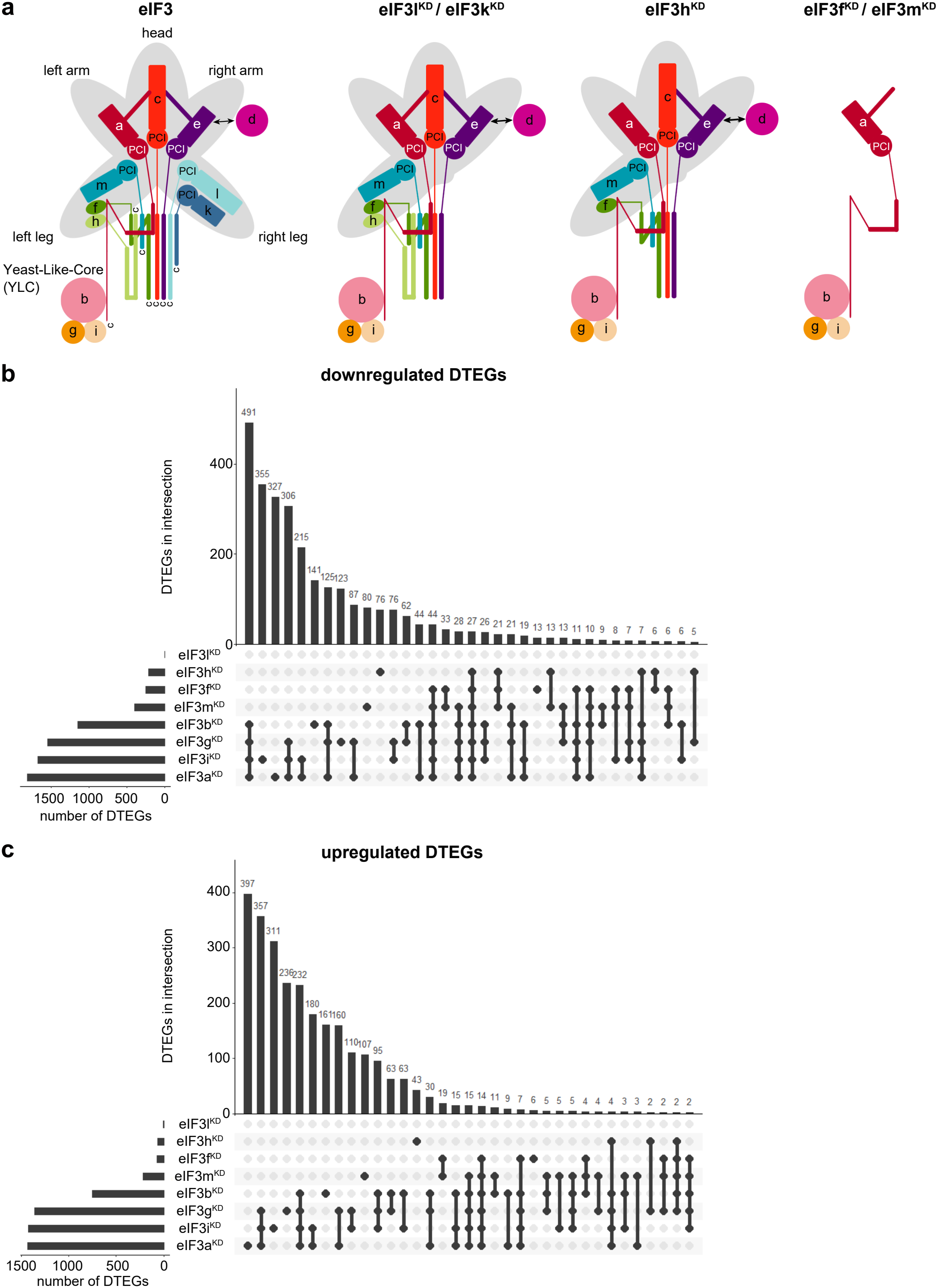
eIF3 complex is modular in nature; knockdowns of eIF3 subunits from the same module produce substantial overlap of DTEGs. (**a**) Schematic model of the human eIF3 complex with anthropometric features and its subcomplexes. eIF3 subunits forming the PCI/MPN octamer are indicated by the grey background. The Yeast-Like Core (YLC) comprising the eIF3 subunits a, b, g, and i is depicted. eIF3 subcomplexes generated in individual KDs are shown. (**b** - **c**) DTEGs shared among individual eIF3 KDs. UpSet plots showing the number of DTEGs in intersections of different sets of significantly downregulated (b) and upregulated (c) DTEGs. Datasets in the intersection are indicated by a dot. The first 35 intersections are shown. The plot was created using the UpSetR package^93^.

Here, we continued this endeavor and analyzed individual KDs of the remaining eIF3 subunits using HeLa cells and our previously established siRNA approach^31,33,34^. Unexpectedly, we found that an intact eIF3 core, comprising subunits eIF3a, eIF3b, eIF3g, and eIF3i, commonly known as the Yeast-Like Core (YLC) (Fig. 1a), is absolutely essential for effective upregulation of ATF4 expression, as it prevents the uncontrolled upregulation of eIF2α-specific PP1 phosphatase subunits GADD34 and CreP under non-stress conditions through highly distinctive mechanisms. Given that eIF3 dysfunction has been linked to numerous cellular pathologies, including cancer^36,52^, our findings, which shed new light on the hitherto least understood phase of the ISR, its onset, suggest that cells with defective eIF3 are unable to activate stress-protective programs.

## RESULTS AND DISCUSSION

### Clustering knockdowns of individual eIF3 subunits, forming the same module, lead to similar phenotypes

To individually knock down the subunits constituting the eIF3 YLC (eIF3a, eIF3b, eIF3g, and eIF3i), subunits of the “left-leg” (eIF3f, eIF3h, eIF3m), and the non-essential subunit eIF3l, which forms the “right-leg” with another non-essential subunit eIF3k (Fig. 1a), in HeLa cells, we employed our well-established siRNA approach^31,33,34^. We then performed Ribosome Profiling (Ribo-seq) and RNA-Seq analyses^53^ using cells treated with non-targeting (NT) siRNA as a control. As determined before, we chose a 72-hour siRNA treatment because it results in the degradation of not only the targeted subunit, but also of all other “co-dependent” eIF3 subunits; i.e. those subunits that are simultaneously degraded as well, leading to disintegration of the eIF3 holocomplex into partial subcomplexes^31,33,34^. We reasoned that under conditions of prolonged imbalance in eIF3 subunits – which occurs in many pathological conditions^36,52^ –the same eIF3 subcomplexes are most likely also present in affected cells. Therefore, our experimental set-up more accurately reflects pathophysiological conditions than if we had focused solely on the rapid degradation of a single eIF3 subunit, which would highly likely leave the existing eIF3 holocomplex largely intact during the course of experiments.

RNA-seq and Ribo-seq libraries were prepared as described previously^51^. At the mRNA level, each targeted subunit was successfully downregulated below the 10% threshold level compared to cells treated with NT siRNA, with the only exception of eIF3a^KD^, the expression of which was typically reduced to around 20% of the NT level (Fig. S1a). The decrease in protein levels mirrored the decrease in mRNA levels, as has been demonstrated several times before (Fig. S1b, Raw Data Fig. 5 and S1)^31,33,34^. The sequenced reads map predominantly to the coding region and exhibit triplet periodicity typical for elongating ribosomes (Fig. S1c, d). A high degree of correlation is observed among biological replicates (n = 3-6), thereby confirming the high reproducibility of the data (Supplementary Excel File 1). The PCA plot shows clustering of the samples into 3 main footprint (FP) groups based on the downregulated subunit: i) NT and eIF3l^KD^, ii) eIF3f^KD^, eIF3h^KD^, and eIF3m^KD^, iii) and eIF3a^KD^, eIF3b^KD^, eIF3g^KD^, and eIF3i^KD^ (YLC) (Fig. S1e). This observation provides further validation of the now widely accepted hypothesis that the eIF3 complex is indeed modular in nature^31–35^. Specifically, the eIF3l and eIF3k subunits form a stable “right leg” dimer and, consequently, a KD of one of its constituents drastically reduces protein levels of the other. As a result, only the 10-subunit eIF3 subcomplex forms (Fig. 1a), which is, however, still fully functional^33^. A little smaller 9-subunit eIF3 subcomplex is generated in eIF3h^KD^, where eIF3h is additionally absent. eIF3f^KD^ and eIF3m^KD^ then reduce the eIF3 complex down to only the YLC subcomplex (Fig. 1a), which is capable of performing at least the basic initiation functions of eIF3 (i.e. the eIF2-TC and mRNA recruitment), resulting in a significant inhibition of translation and growth^33^. In contrast, eIF3a^KD^ and eIF3b^KD^ essentially destroy the entire eIF3 complex, leading to a critical drop in translation initiation rates and subsequent cell death. Finally, eIF3g^KD^ and eIF3i^KD^ significantly reduce the overall eIF3 amount in cells, which has similar consequences as in the previous case (see further below)^31,33,34^.

### eIF3 modules display unique portfolios of differentially expressed genes

Since numerous reports highlight the direct involvement of eIF3 in the regulation of translation of selected mRNAs, we focused our attention primarily on mRNAs with significantly altered translation efficiency (Differential Translation Efficiency Genes, DTEGs) with help of the DESeq2 package^54^. The number of DTEGs varies greatly for different targeted eIF3 subunits. Specifically, in the case of eIF3l^KD^, translation of only two mRNAs is altered, while eIF3f^KD^, eIF3h^KD^, and eIF3m^KD^ leads to differential translation of hundreds of mRNAs (315, 274, and 612, respectively), and the largest number of mRNAs is expectedly affected in eIF3a^KD^, eIF3b^KD^, eIF3g^KD^, and eIF3i^KD^ (3239, 1896, 2901, and 3106, respectively) (Supplementary Excel File 1). In all cases except for eIF3l^KD^, where those two DTEGs are upregulated, more DTEGs are downregulated than upregulated, which is expected when the function of an essential component of the canonical translation machinery is disturbed.

A considerable degree of overlap is observed among the individual groups of mRNAs affected by loss of distinct eIF3 subunits, again especially among mRNAs regulated by subunits from the same eIF3 module. In fact, the number of DTEGs commonly downregulated in response to KD of any of the YLC subunits (eIF3a, eIF3b, eIF3g, and eIF3i) is higher than the number of DTEGs uniquely downregulated by KD of each YLC subunit individually (Fig. 1b). Noteworthy, KDs of eIF3f and eIF3m, as well as of eIF3f, eIF3h, and eIF3m share a substantial number of DTEGs specifically downregulated in these KDs, however, in contrast to YLC KDs, the majority of downregulated DTEGs are unique in eIF3h^KD^ and eIF3m^KD^ (Fig. 1b), suggesting more specific contributions of the latter subunits to mRNA-specific translational control. Nonetheless, overall, our findings once again reaffirm the idea that eIF3 works predominantly in modules, in which the individual contributions of each subunit to the module’s functionality are technically indistinguishable. It is therefore necessary to assess the effects caused by a deregulated level of one subunit in the context of the corresponding modules/subcomplexes into which the eIF3 complex is broken down.

Interestingly, the extent of response to eIF3g^KD^ and eIF3i^KD^ is very similar to eIF3a^KD^ and eIF3b^KD^, even though the impact on the integrity of the eIF3 complex by KDs of the former small subunits is proportionally smaller^31,33^. Note that KDs of eIF3g and eIF3i do not split eIF3 into partial subcomplexes but rather reduce the total level of the eIF3 complex by >50%, with a significant portion of the remaining complex lacking precisely these two subunits. It is therefore highly likely that the total amount of functional eIF3 falls below a critical threshold with dramatic consequences on cell proliferation and translation. Another important aspect to consider is the fact that eIF3g and eIF3i reside near the ribosomal mRNA entry channel, where they have been proposed to support scanning of 48S PICs, at least in yeast and *C. elegans*^37,55,56^. Not surprisingly, eIF3g and eIF3i were also implicated in translation of selected mRNAs in these organisms^37,57^. Collectively, these reports thus bring these two small subunits to the forefront of eIF3’s engagement in the mRNA-specific translational control, providing a conceivable explanation for the robustness of their effects observed in this study.

The proportion of DTEGs upregulated in response to KD of individual eIF3 subunits displays a similar but less pronounced “overlapping” pattern in the case of the YLC and the eIF3f and eIF3m part of the left leg, compared to downregulated DTEGs. Interestingly, no common upregulated DTEGs were found for KDs of the eIF3f-h-m module KD as whole (Fig. 1c).

### Disbalanced levels of eIF3 subunits disrupt nutrient sensing network, ER protein quality control and lysosomal homeostasis

The KEGG enrichment analysis of DTEGs that were downregulated in response to the depletion of the YLC subunits identified numerous terms associated with neurodegeneration (“Pathways of neurodegeneration – multiple diseases“, “Alzheimer disease“, “Huntington’s disease”, “Parkinson disease” etc.) (Fig. S2). These findings indicate that the eIF3 integrity is most probably markedly impaired in these diseases, either as a cause or as a consequence of disruptions of the underlying pathophysiological processes, such as impaired protein folding, mitochondrial homeostasis, and dysregulated autophagy-lysosomal pathway^21,58–61^. In support, terms like “Endocytosis” and “Cellular senescence” feature among significantly downregulated KEGG terms in KDs of the YLC subunits (Fig. S2). Furthermore, neurodegeneration has been found to be associated with dysregulation in numerous signaling pathways that we also identified in these KDs, as well as in the eIF3f^KD^ and eIF3m^KD^, such as “FoxO signaling pathway”, “Wnt signaling pathway” “mTOR signaling pathway”, and “MAPK signaling pathway”. Indeed, we have only recently identified impaired MAPK signaling also in the eIF3d^KD^ and eIF3e^KD51^. In contrast, the eIF3h^KD^ generated more diverse terms, further indicating that eIF3h regulates distinct portfolio of mRNAs.

Due to the overall lower number of upregulated DTEGs, the KEGG enrichment analysis did not yield any significant results for the eIF3f^KD^, and only a handful of significantly enriched terms for eIF3b^KD^, eIF3h^KD^ and eIF3m^KD^ (Fig. S3). As for the remaining KDs of the YLC, the KEGG analysis produced largely non-overlapping terms, except for “Integrin signaling”, “Cytoskeleton in muscle cells” and “Selenocompound metabolism”, the latter of which was also identified in the eIF3b^KD^ (Fig. S3). For selenoproteins to be produced efficiently, the UGA stop codon in their coding mRNAs must be recognized by a specific selenocysteine tRNA^Sec^ in complex with dedicated protein factors^62^. Since eIF3 has been implicated in controlling the balance between termination fidelity and propensity for stop codon readthrough^63–65^, this observation could indicate that intact eIF3, particularly its entire YLC core, keeps selenoprotein synthesis under tight control. Alternatively or in addition, some selenoprotein mRNAs are susceptible to NMD-mediated degradation due to the presence of a stop codon in their coding sequence^66,67^, and the eIF3g^KD^ has been shown to inhibit NMD, which could increase selenoprotein production^68^.

Furthermore, “Lysosome biogenesis” and several terms associated with various types of amino acid and fatty acids metabolism, such as “Arginine and proline metabolism”, “Fatty acid metabolism”, “Fatty acid elongation”, or “Valine, leucine and isoleucine degradation” were also identified. Notably, some of them were previously identified as the top upregulated terms also in the eIF3d^KD^ and eIF3e^KD51^, suggesting their subunit-nonspecific character. It should be noted that the lysosome serves as a central hub for metabolic signal transduction and detection of variations in nutrient levels^69,70^, which probably explains the causative connection between the lysosome and metabolism-associated terms in both down- and upregulated DTEGs, for which intact eIF3 seems to play an important role.

In summary, the presented findings demonstrate that downregulation of the integral eIF3 subunits is associated with disturbances in stress-protective processes that are dysregulated in neurodegenerative diseases, specifically nutrient sensing, ER protein quality control and lysosomal homeostasis. These observations thus indicate that the proper eIF3 functioning has a protective role, preventing neurodegeneration and neurodevelopmental disorders, some of which have indeed been indirectly associated with disbalanced eIF3 levels^52^.

### Transcripts with distinct mRNA features acting *in cis* are affected in accordance with the eIF3 modularity

Next, we correlated translation efficiencies in individual KDs with various transcript features (Fig. 2a). Strikingly, we found that genes affected by the depletion of YLC subunits and those affected by the depletion of all left leg subunits exhibit virtually opposite characteristics. Specifically, GC-rich transcripts (incl. the 5’ leader and 3’ trailer) tend to be downregulated in eIF3a^KD^, eIF3b^KD^, eIF3g^KD^ and eIF3i^KD^, but upregulated in eIF3f^KD^ eIF3h^KD^, and eIF3m^KD^. Conversely, longer translons with longer 5’ and 3’ leaders have a tendency to be downregulated in the latter KDs. In addition, there is a marked preference for translation of transcripts with fewer or none uTranslons in the eIF3f^KD^, eIF3h^KD^ and eIF3m^KD^ (Fig. 2a). This is consistent with previous studies showing the importance of the left leg, and in particular of eIF3h, for translation reinitiation (eIF3a ensures this role in the budding yeast)^26,71,72^.

**Figure 2.**
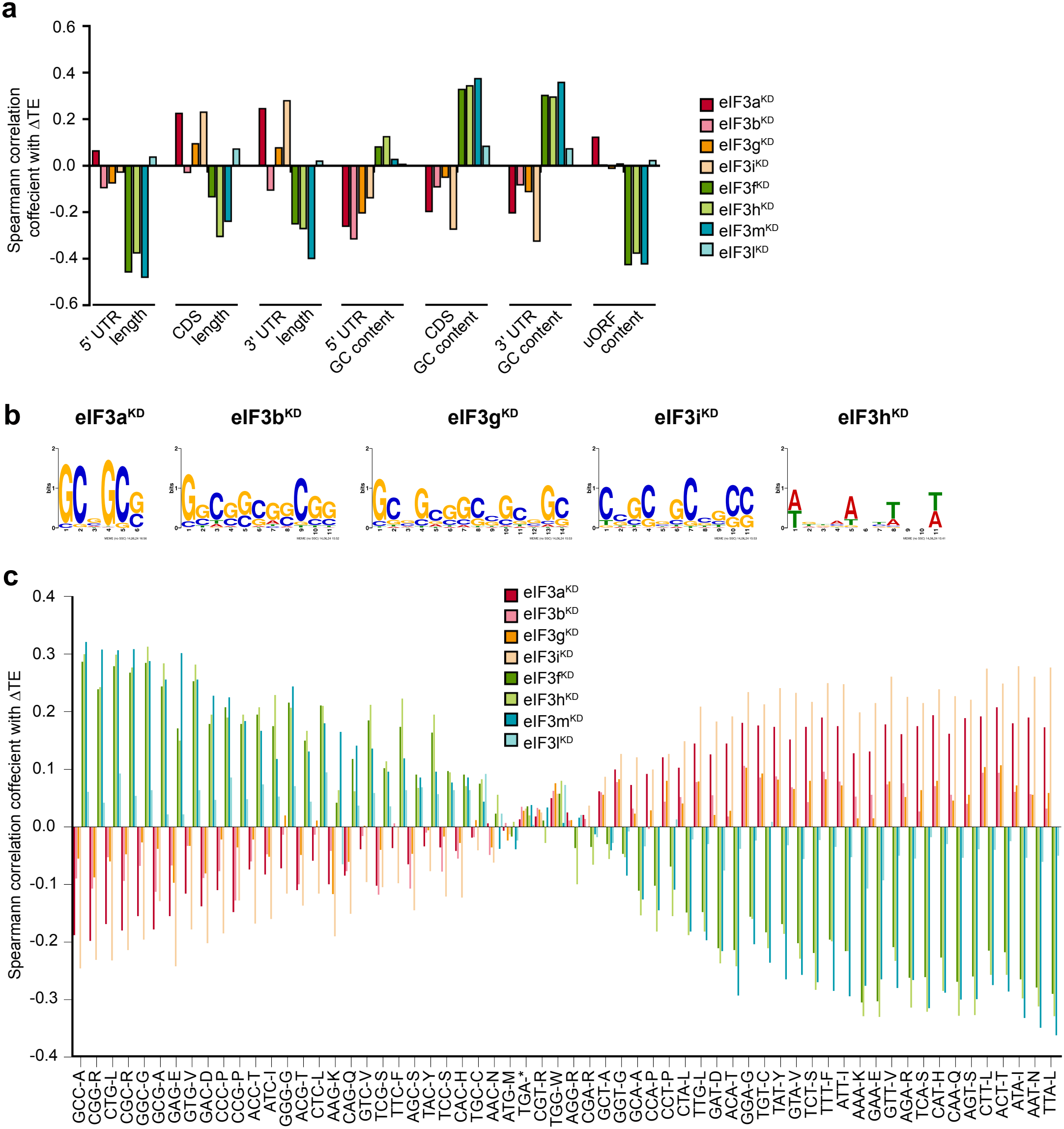
Correlation between translation efficiencies in individual eIF3 KDs and various transcript features. (**a**) Bar plot showing the Spearman correlation between the observed ΔTE values for all genes in each knock-down and different mRNA features (5’ leader, 3’ trailer, or CDS length or GC content, uORF content in 5’ leader). (**b**) Motifs significantly enriched in downregulated DTEGs in indicated KDs. The motif search was performed using MEME v. 5.5.5^91^. (**c**) Bar plot showing the Spearman correlation between the observed ΔTE values for all genes with assigned adjusted p-values in each knock-down and codon frequency.

A search for enriched motifs in the 5’ leaders of DTEGs downregulated in KDs of the YLC subunits yielded motifs composed exclusively of Gs and Cs, whereas in eIF3h^KD^, the only significant motif comprises mainly As and Ts (Fig. 2b). No significant results were obtained for eIF3f^KD^, eIF3m^KD^ and eIF3l^KD^. A high GC content in the 5’ leader may indicate a presence of secondary structures. It is therefore conceivable that the drastic disintegration of eIF3, which occurs in the YLC KDs, renders the aberrant scanning complex incompetent to resolve them. Indeed, the importance of eIF3g and eIF3i for translation of transcripts with structured 5’ leaders has been shown previously^37,55^. In contrast, eIF3f, eIF3h, and eIF3l are not known to be required for scanning.

Focusing on the GC content within the coding sequences that showed negative correlation with ΔTE of YLC KDs, we hypothesized that the impairment of eIF3 as a whole, as opposed to just the f-h-m module, might have a differential impact on mRNAs depending on codon usage, which was indeed observed (Fig. 2c). Specifically, genes encompassing optimal codons are more likely to be downregulated in KDs of the YLC subunits and upregulated in eIF3f^KD^, eIF3h^KD^ and eIF3m^KD^ and *vice versa*. Given that genes with codons ending with A/T (AT3 codons) are often associated with proliferation, whereas genes with codons ending with G/C (GC3 codons) are connected with more specialized programs such as differentiation^73–75^, we speculate that under conditions of the wholesale eIF3 disintegration, a robust drop in expression of mRNAs ensuring these specialized programs allows relatively sustainable expression of mRNA maintaining basic proliferation functions of a cell. Conversely, functional YLC, which ensures basic initiation functions^31^, may still allow some of the specialized programs to materialize.

### Disintegration of the functional eIF3 core significantly decreases basal level of eIF2α phosphorylation under non-stress conditions

As demonstrated above, differential expression analysis revealed that upon KDs of the core eIF3 subunits, KEGG terms related to neurodegeneration were enriched in downregulated DTEGs. As it is known that pathogenesis of neurodegenerative diseases is closely linked with chronic cellular stress and dysregulation of the integrated stress response (ISR)^76^, we decided to examine whether KDs of the YLC subunits alter the p-eIF2α level as a marker of cellular stress. To do that in a quantitative manner, the Jess Automated Western Blot System (ProteinSimple) was employed. Strikingly, we found that the level of p-eIF2α in YLC KDs decreased significantly below the basal level typically observed in translating, non-stressed cells (Fig. 3a, Source Data Fig. 3-7). In contrast, we did not observe any significant changes in the p-eIF2α status in eIF3f^KD^, eIF3h^KD^, eIF3m^KD^ and eIF3l^KD^.

**Fig. 3.**
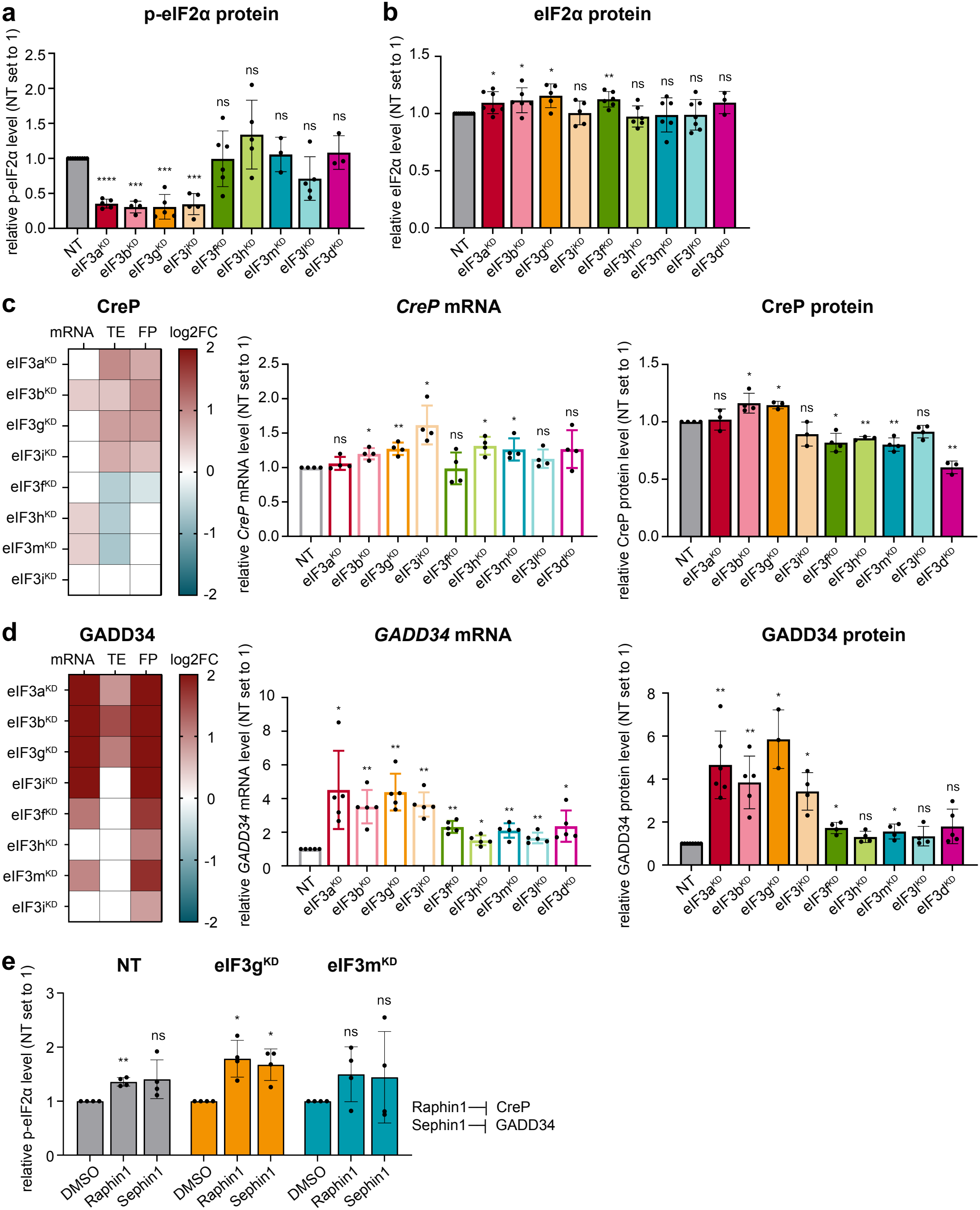
Disintegration of the functional eIF3 core triggers robust GADD34 and CreP expression resulting in atypical eIF2α dephosphorylation under non-stress conditions. (**a**) JESS analysis of the relative protein levels of p-eIF2α performed in cells with the indicated eIF3 KDs and the NT control normalized to the total protein levels. Plots show mean ± SD; NT control was set to 1; dots represent results from individual biological replicates (n ≥ 3). Shapiro-Wilk test was used to test for normal distribution; One sample t-test was used for statistical evaluation (* p < 0.05, ** p < 0.01, *** p < 0.001, ns - not significant). (**b**) Same as in (a) only the eIF2α total protein levels are shown. (**c**) *Left*, a heatmap showing the log2 fold-change values of CreP from differential expression analysis of FP, TE and mRNA in indicated eIF3 KDs. Negative values indicating a significant downregulation are in shades of blue, while positive values showing significant upregulation are in shades of red; white - not significant p-adjusted value. *Middle*, relative mRNA levels of *CreP* normalized to *ALAS1* and *NONO* levels. Plots show mean ± SD; NT control = 1; dots represent results from individual biological replicates (n ≥ 4). Shapiro-Wilk test was used to test for normal distribution; One sample t-test was used for statistical evaluation (* p < 0.05, ** p < 0.01, *** p < 0.001, ns - not significant). *Right*, relative protein levels of CreP normalized to the total protein levels. Plots show mean ± SD; NT control = 1; dots represent results from individual biological replicates (n ≥ 3). Shapiro-Wilk test was used to test for normal distribution; One sample t-test was used for statistical evaluation (* p < 0.05, ** p < 0.01, *** p < 0.001, ns - not significant). (**d**) Same as in (c) only for GADD34. (**e**) JESS analysis of the p-eIF2α protein levels performed in cells with the indicated eIF3 KDs and the NT control treated with CreP and GADD34 inhibitors. Before harvesting, cells were incubated for 1 h with 10 μM Raphin1 to inhibit CreP, or 50 μM Sephin1 to inhibit GADD34, or with DMSO as a control. The relative p-eIF2α protein level was normalized to the total protein. Plots show mean ± SD; DMSO control was set to 1; dots represent results from individual biological replicates (n = 4). Shapiro-Wilk test was used to test for normal distribution; One sample t-test was used for statistical evaluation (* p < 0.05, ** p < 0.01, *** p < 0.001, ns - not significant).

It is important to mention that in all downregulations studied here except for eIF3l^KD^ and eIF3h^KD^, the levels of the “right arm” subunits (eIF3d and eIF3e) are severely compromised^33^. Moreover, eIF3d has been attributed various specialized functions including cell adaptation to different stresses^29,30,43^. Therefore, to rule out the possibility that the observed changes in KDs of the YLC subunits are primarily caused by the eIF3d deficiency, we also examined the p-eIF2α status in eIF3d^KD^. Since no significant difference was observed, we attribute the observed effect solely to the disintegration of the functional eIF3 core (Fig. 3a, Source Data Fig. 3-7). Importantly, the steady-state level of the eIF2α protein remains unchanged upon KDs of all tested eIF3 subunits, except for eIF3a^KD^, eIF3b^KD^, eIF3g^KD^, and eIF3f^KD^, where the eIF2α level is slightly increased (rather than decreased, which could explain the observed phenotype) (Fig. 3b, Source Data Fig. 3-7).

### YLC disintegration triggers robust GADD34 expression resulting in atypical eIF2α dephosphorylation under non-stress conditions

Next, we wished to elucidate the underlying mechanism of the reduced p-eIF2α in KDs of YLC subunits under non-stress conditions. Typically, p-eIF2α is dephosphorylated by the phosphatase PP1, whose substrate specificity is orchestrated by one of its two eIF2α-specific targeting subunits: CreP (*PPP1R15B*), which is constitutively expressed, or GADD34 (*PPP1R15A*), whose expression is triggered by ATF4 during the course of ISR^22,23^. Our Ribo-seq data (mRNA-seq, density of FPs and TE) suggested that the levels of the two PP1 subunits, PP1α (*PPP1CA*) and PP1γ (*PPP1CC*), are moderately translationally downregulated specifically in KDs of the YLC subunits (Fig. S4a). In contrast, the CreP protein levels (FP and TE) are significantly upregulated in KDs of the YLC subunits in non-stress conditions, while they remain unchanged or even modestly downregulated in KDs of other eIF3 subunits (Fig. 3c – left panel, Fig. S4b, and Source Data Fig. 3-7). At the same time, the CreP mRNA levels remain mostly unchanged in all KDs. This observation could at least partially explain the observed p-eIF2α pattern (Fig. 3a). Subsequent qPCR analysis confirmed moderate to no changes in the CreP mRNA levels across all KDs (Fig. 3c – middle panel, Source Data Fig. 3-7), and the JESS analysis corroborated decreased CreP protein levels in KDs of eIF3f, eIF3h, eIF3m, and eIF3d, and no changes in eIF3l^KD^ (Fig. 3c – right panel, Source Data Fig. 3-7). The increase in CreP protein levels was found significant only in the KDs of the eIF3b and eIF3g subunits of the YLC (Fig. 3 – right panel).

In contrast, the Ribo-seq, qPCR and JESS analyses all nicely agree on a robust increase in both mRNA and protein levels of GADD34 in KDs of the YLC subunits, whereas KDs of all other eIF3 subunits tested resulted in a much smaller or no increase in these levels (Fig. 3d, Fig. S4b, and Source Data Fig. 3-7). These findings thus suggest that the robust increase in the levels of the active GADD34 phosphatase subunit may be primarily responsible for the significant decrease in the p-eIF2α status in KDs of the YLC subunits under non-stress conditions.

To further explore the role of both eIF2α phosphatase regulatory subunits in this phenomenon, we examined the p-eIF2α levels in the selected eIF3 KD cells after 1 h of exposure to 10 µM Raphin1 (the CreP inhibitor) or 50 µM Sephin1 (the GADD34 inhibitor)^77,78^ (Fig. 3e, Source Data Fig. 3-7). We chose eIF3g^KD^ as the YLC representative because: a) it works as a partial eIF3 degron, as explained above, b) the decrease in p-eIF2α levels in eIF3g^KD^ is comparable to those observed in other YLC KDs, and c) the extent of GADD34 upregulation is one of the most prominent (Fig. 3c). eIF3m^KD^ was selected as a control due to its general tendency to exhibit the most pronounced phenotype of all “left leg” subunits, and also because KD of any of these subunits, including eIF3m, has no effect on p-eIF2α (Fig. 3a).

First, treatment with either inhibitor led to a moderate increase (∼1.2-1.3–fold) in p-eIF2α in NT cells (Fig. 3e) that was, however, statistically significant only in the case of Raphin1. Nonetheless, these results demonstrated the expected efficacy of both inhibitors. Next, we hypothesized that i.) Sephin1 would increase p-eIF2α levels in the eIF3g^KD^ cells significantly higher than Raphin1, and ii.) also higher than Sephin1 in NT and eIF3m^KD^ cells. In accord with the latter rational, we observed a statistically significant ∼1.8-fold increase in p-eIF2α levels in Sephin1-treated eIF3g^KD^ cells compared with a mild and statistically insignificant increase in NT and eIF3m^KD^ cells (Fig. 3e), which exhibit normal levels of both p-eIF2α and the GADD34 protein (Fig. 3a, d). Contrary to our former reasoning, however, no clear difference was observed between the inhibition of CreP and GADD34 in eIF3g^KD^ cells (Fig. 3e). Nonetheless, considering that CreP is expressed constitutively, it stands to reason that its inhibition will show an effect even under non-stress conditions, which should be particularly evident in cells with significantly reduced p-eIF2α levels but increased CreP levels, as observed in eIF3g^KD^ (Fig. 3a, c). This rationale explains why Raphin1 significantly increased p-eIF2α levels in eIF3g^KD^ and, to a markedly lesser extent, in the NT cells as well. The fact that we did not observe any significant effect in eIF3m^KD^ cells treated with Raphin1 could then be attributed to the significantly decreased protein levels of CreP in these cells (Fig. 3c).

Collectively, the fact that we observed a similar increase in p-eIF2α levels in eIF3g^KD^ cells with both inhibitors suggests that the significantly increased expression of both CreP and GADD34 in YLC KDs collectively contributes to the substantial reduction in p-eIF2α levels in these KD cells.

### Disintegration of the eIF3 core impairs basal ATF4 translation under non-stress conditions

The master regulator of ISR is the transcription factor ATF4, whose expression – and therefore its (in)activity – is determined by the p-eIF2α levels^8^. Under non-stressed conditions, when there is sufficient amount of the eIF2-TC due to low levels of p-eIF2α, the ATF4 protein is produced in minimal amounts that are not detectable by western blotting (see below). However, when eIF2α is phosphorylated by one of its four stress-responsive kinases, the eIF2-TC cannot be formed effectively, leading to the general translational shutdown, accompanied by a paradoxical yet well-studied increase in ATF4 translation. This rapid and robust ATF4 translational upregulation occurs through a combination of delayed translational reinitiation (REI) and ribosome queuing in the overlapping uTranslon2-*ATF4* region^13–15^. Elevated ATF4 levels in turn activate transcription of genes associated with the stress response (reviewed here^1^), one of them being GADD34^79^. To examine whether increased levels of GADD34 and CreP – resulting in the near-complete depletion of p-eIF2α in KDs of YLC subunits under non-stressed conditions – has a negative impact on basal ATF4 expression, we examined the ATF4 Ribo-seq expression profile specific for each KD studied.

First, we noticed an increase in the *ATF4* mRNA levels, mainly in response to KDs of the YLC subunits (Fig. 4a, Source Data Fig. 3-7; mRNA-seq analysis). The averaged FP density across the ATF4 translon (note that differential expression analysis works with reads that map only to the coding regions) largely mirrored differentially increased mRNA levels in individual KDs (Fig. 4a, Source Data Fig. 3-7; FP). Importantly, no changes in TEs offsetting the increase in mRNA levels were observed with any of the KDs (Fig. 4a, Source Data Fig. 3-7; TE). This strongly suggests that the increase in FPs mostly reflects the increased mRNA levels; i.e. it is not driven by any specialized regulatory mechanism and/or may in fact arise from 80S ribosomes getting stuck on the *ATF4* mRNA (see below). Increased *ATF4* mRNA levels across all KDs studied were confirmed by qPCR (Fig. 4b, Source Data Fig. 3-7). It is noteworthy that an increase in *ATF4* mRNA has been previously observed as one of the hallmarks of the stress response^80–83^, further supporting the idea that impairment of the eIF3 integrity triggers stress response. The molecular mechanism underlying this transcriptional upregulation is currently unclear to us.

**Fig. 4.**
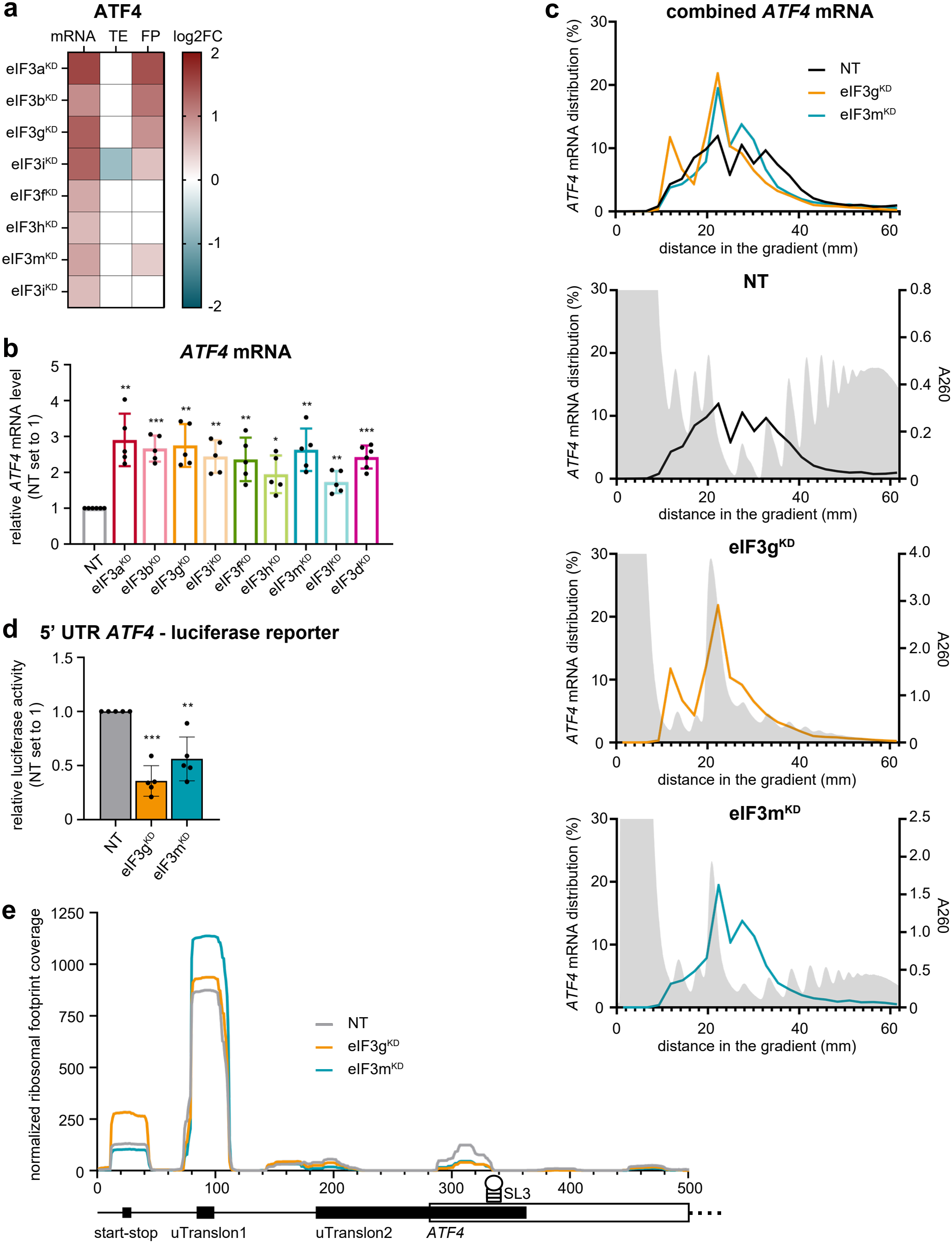
Disintegration of the eIF3 core impairs basal ATF4 translation under non-stress conditions. (**a**) A heatmap showing the log2 fold-change values for ATF4 from differential expression analysis of FP, TE and mRNA in indicated KDs. Negative values indicating a significant downregulation are in shades of blue, while positive values showing significant upregulation are in shades of red; white - not significant p-adjusted value. (**b**) Relative mRNA levels of *ATF4* normalized to *ALAS1* and *NONO* levels. Plots show mean ± SD; NT control was set to 1; dots represent results from individual biological replicates (n ≥ 5). Shapiro-Wilk test was used to test for normal distribution; One sample t-test was used for statistical evaluation (* p < 0.05, ** p < 0.01, *** p < 0.001, ns - not significant). (**c**) Polysome profiles obtained by monitoring absorbance at 260 nm across 20–60% sucrose gradients are indicated by the grey area. Polysomal distribution of the *ATF4* mRNA in NT, eIF3g^KD^ and eIF3m^KD^ measured by qPCR is indicated by the solid line. RNA was isolated from sucrose gradient fractions; each fraction was spiked with yeast *RPL41* mRNA for normalization purposes (see methods for details). Representative data from one experiment are shown. Experiment was repeated three times with similar results. (**d**) Luciferase reporter analysis of the ATF4 expression in selected eIF3 KDs. The NT, eIF3g^KD^, and eIF3m^KD^ cells were transfected with a reporter plasmid containing the intact full-length 5’ leader of *ATF4* with the first 28 amino acids of the *ATF4* translon (containing the full length uTranslon2), followed by a Renilla luciferase translon without its AUG in frame with that of *ATF4*. The reporter plasmid also contains a Firefly luciferase gene as a separate translon under different promoter without any regulatory 5’ leader for normalization purposes. Measured activity of both luciferases was normalized to their respective mRNA levels and, subsequently, the Renilla activity was expressed as the relative activity to that of Firefly. While normalization to mRNA levels accounts for different transfection efficiency and transcription rates in different eIF3 KD cells, the normalization to Firefly expression accounts for different translation rates. Plots show mean ± SD; NT control was set to 1; dots represent results from individual biological replicates (n = 5). Shapiro-Wilk test was used to test for normal distribution; One sample t-test was used for statistical evaluation (* p < 0.05, ** p < 0.01, *** p < 0.001, ns - not significant). (**e**) Normalized ribosomal footprint coverage along the first 500 nucleotides of the *ATF4* mRNA (ENST00000674920). Average of all replicates is shown. Footprint coverage was normalized to all footprints mapping to the *ATF4* mRNA. Schematics with regulatory elements of the *ATF4* mRNA is shown at the bottom (see text for details).

Since the ATF4 protein levels under non-stress conditions are below the detection limit of western blotting, we were unable to examine the impact of the near-complete depletion of p-eIF2α on basal ATF4 expression in the selected eIF3 KDs. To circumvent this problem, we examined the association of *ATF4* mRNA with actively translating ribosomes (polysomes) (Fig. 4c, Source Data Fig. 3-7) as a proxy for translational regulation of ATF4 expression in the eIF3 KDs under non-stress conditions; taking into account the expectedly compromised initiation rates in the individual KDs. Using this technique, we observed nearly a complete depletion of the *ATF4* mRNA from polysomes in the eIF3g^KD^ cells accompanied by a marked accumulation of *ATF4* mRNA in the 80S monosomal peak and, most importantly, in the 40S fractions when compared to the NT cells (Fig. 4c). Since the control *GAPDH* mRNA sedimented in polysomal fractions and we did not observe its accumulation in the 40S peak in the eIF3g^KD^ (Fig. S5), we believe that the observed polysomal run-off of *ATF4* mRNA cannot be attributed solely to generally impaired translation (see also below). This is further supported by comparable protein levels of the GAPDH protein in NT and eIF3 KDs (Fig. S1b and Fig. 5c). Therefore, we conclude that under non-stress conditions, despite increased *ATF4* mRNA levels, less – rather than more – ATF4 protein is made. In eIF3m^KD^, the amount of *ATF4* mRNA at the monosome peak also expectedly increased; however, no 40S peak was observed and a significant portion of *ATF4* mRNA remained bound to polysomes, particularly disomes and, to a lesser extent, trisomes (Fig. 4c). This observation was further confirmed by a luciferase reporter assay, which fully accounts for differences in the overall translational rates, and in which the relative expression of the *Renilla* translon under control of the *ATF4* 5’ leader was lower in eIF3g^KD^ compared to eIF3m^KD^ (Fig. 4d; Source Data Fig. 3-7).

**Fig. 5.**
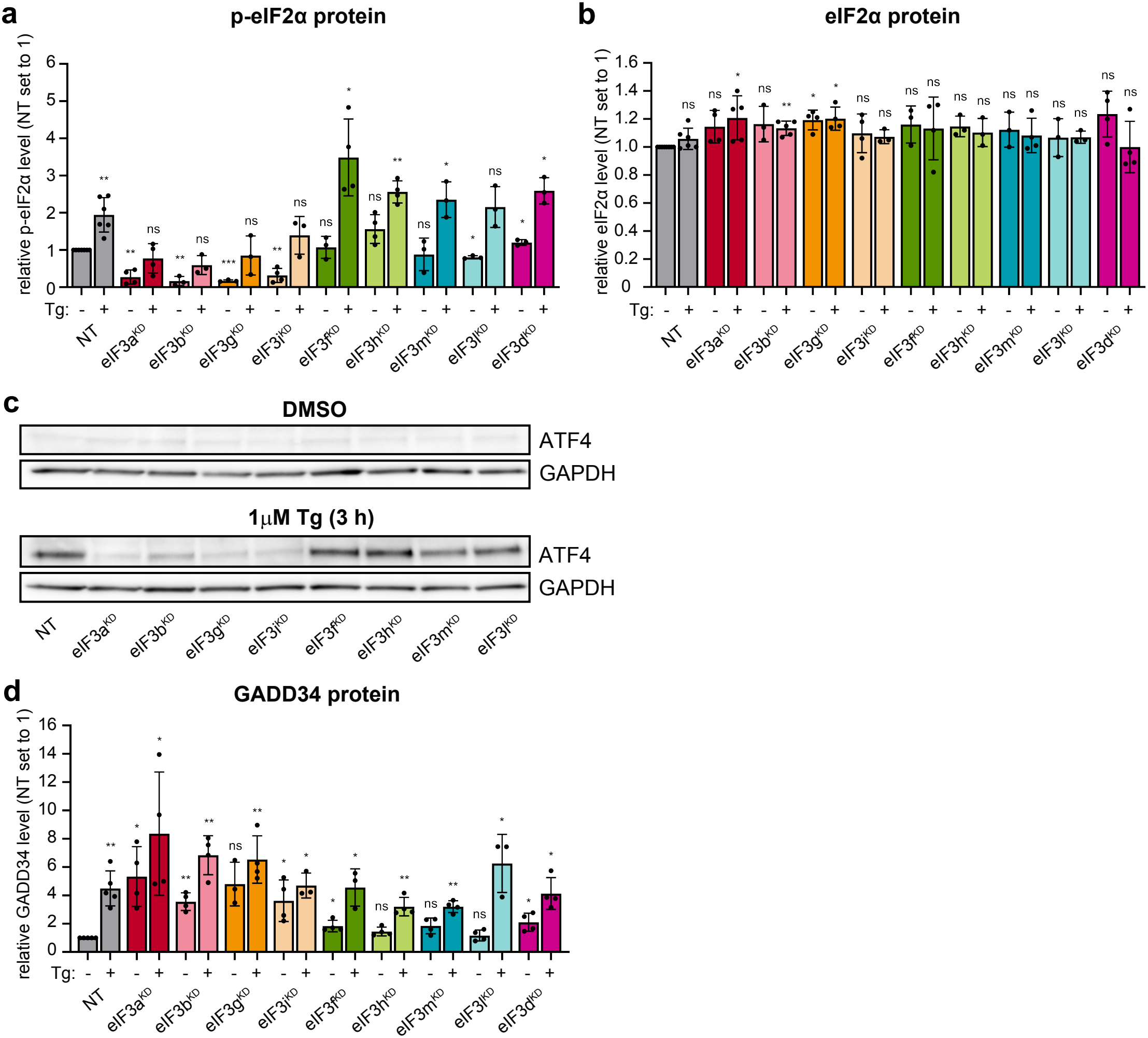
Disintegration of the eIF3 core severely perturbs the ER stress response. (**a**) JESS analysis of the stress-induced upregulation of p-eIF2α levels performed in cells with the indicated eIF3 KDs and the NT control. Before harvesting, cells were incubated for 3 h with 1 μM Thapsigargin to induce ER stress or with DMSO as a stress-free control. The relative p-eIF2α protein level was normalized to the total protein. Plots show mean ± SD; NYT + DMSO control was set to 1; dots represent results from individual biological replicates (n ≥ 3). Shapiro-Wilk test was used to test for normal distribution; One sample t-test was used for statistical evaluation (* p < 0.05, ** p < 0.01, *** p < 0.001, ns - not significant). (**b**) Same as in (a) only the eIF2α total protein levels are shown. (**c**) Western blot analysis of the stress-induced upregulation of ATF4 performed in cells with the indicated eIF3 KDs and the NT control. Before harvesting, cells were incubated for 3 h with 1 μM Thapsigargin to induce ER stress or with DMSO as a stress-free control. GAPDH was used as a loading control. Representative image from one experiment is shown, experiment was performed three times with similar results. (**d**) Same as in (a) only the GADD34 total protein levels are shown.

Downregulation of ATF4 expression could be caused not only by higher-than-normal eIF2-TC levels due to high GADD34 levels, which further potentiate the inhibitory effect of uTranslon2 on delayed REI mechanism required for ATF4 translation, but also by malfunctioning of other cis-acting elements in the 5’ leader of the *ATF4* mRNA. As aforementioned, in addition to short uTranslon1 and uTranslon2, which overlaps with the main coding region of ATF4, there is also the elongation-less start-stop element at the very beginning of the 5’ leader and the ribosome queuing-promoting stem-loop SL3, which is situated in the uTranslon2-*ATF4* overlap^14,17^ (Fig. 4e). Therefore, we examined the footprint coverage in the 5’ leader of *ATF4* in more detail. While no dramatic differences between eIF3g^KD^ and eIF3m^KD^ were observed around SL3 and AUG of uTranslon2, we saw more than a 2-fold increase in FP accumulation at the start-stop element in eIF3g^KD^ compared to eIF3m^KD^ and NT (Fig. 4e). Given that start-stop is a well-known inhibitory feature of *ATF4* expression, where ribosomes stall even in wild type (wt) cells under any conditions^14,17,27^, this result suggests that the core eIF3 is required to mitigate its effect. It could be achieved by promoting leaky scanning through its AUG. Furthermore, it could also be achieved by blocking the initiation-termination cycling, which probably occurs at any start-stop element, as we recently proposed^17^. This blockage release would enable ribosomes engaged in non-canonical termination, which is an inherent characteristic of elongation-less start-stop elements, to resume scanning downstream toward uTranslon1. In any case, the strong roadblock present at the very beginning of the 5’ leader, which prevents other ribosomes from loading, could indeed stand behind the pronounced accumulation of the *ATF4* mRNA in the 80S monosomal peak in eIF3g^KD^ (Fig. 4c). In contrast, we observed ∼1.25-fold increase in FP coverage over uTranslon1 specifically in eIF3m^KD^ (Fig. 4e). This observation, whose molecular nature is unclear, indicates that uTranslon1 translation is probably slower in eIF3m^KD^, which may reduce the ribosomal flow downstream, which could explain a partial shift of *ATF4* mRNA from heavy to lighter polysomes in this KD (Fig. 4c).

Taken all together, we propose that the dramatic decrease in the p-eIF2α levels in KDs of YLC subunits results in the previously unrecognized reduction in basal ATF4 translation under non-stress conditions due a combined effect of the reduced ability of 80S ribosomes to get past the inhibitory start-stop, in addition to higher-than-normal levels of the eIF2-TC, which further prevent ribosomes from reaching the *ATF4* translon past uTranslon1 translation.

### Disintegration of the eIF3 core severely perturbs the ER stress response

Next, we wished to address whether the cells with reduced p-eIF2α levels and diminished basal ATF4 expression are still capable to induce translation of ATF4 in response to stress. We began by showing that treatment with 1 µM thapsigargin (Tg) for 3 h resulted in increased p-eIF2α across all samples (Fig. 5a, Source Data Fig. 3-7). However, since the level of p-eIF2α in KDs of the YLC subunits is very low under non-stressed conditions, the total proportion of the phosphorylated eIF2α protein under stress – despite this Tg-stimulated increase – remains generally lower than basal levels in DMSO-treated NT cells. Importantly, total eIF2α protein levels remain unchanged (Fig. 5b, Source Data Fig. 3-7). Next, we used western blotting to analyze ATF4 protein levels in DMSO-treated *vs.* Tg-treated conditions across all KDs studied. Consistently, we observed that KDs of the YLC subunits, but not of the left leg subunits and eIF3l, dramatically mitigated ATF4 upregulation in response to ER stress, the protein level of which remained largely undetectable as in the DMSO-treated NT control (Fig. 5c, Raw Data Fig. 5 and S1). Hence, a failure to upregulate ATF4 inversely correlates with robustly increased expression of GADD34 and decreased p-eIF2α levels under non-stress conditions. These findings strongly suggest that the unleashed GADD34 activity greatly contributes to the severely perturbed ER stress response in KDs of the YLC subunits. Moreover, Tg-induced upregulation of GADD34 was also partly diminished in YLC KDs, leading only to ∼1.5-fold increase in GADD34 protein levels compared to >2-fold increase in other eIF3 KDs and ∼4-fold in the NT control, which corresponds well with the blunted ATF4 upregulation (Fig. 5d, Source Data Fig. 3-7). These observations strongly suggest that distinct transcriptional programs are responsible for GADD34 upregulation under typical stress conditions (ATF4-mediated) *versus* “non-canonical stress” situations with compromised eIF3 functioning (ATF4-independent).

We then sought to identify potential transcriptional activator(s) that might be responsible for this novel and unexpected aspect of GADD34 transcriptional upregulation. TFEB has been, besides the stress-specific ATF4, the only other transcription factor proposed to stimulate *GADD34* mRNA transcription^84,85^. Therefore, we simultaneously knocked down both TFEB and eIF3g but observed no impact on the elevated *GADD34* mRNA levels compared to eIF3g^KD^ cells; furthermore, TFEB^KD^ alone showed no effect on the *GADD34* mRNA levels as well (data not shown). In any case, the search for the activator responsible for this ATF4-independent effect remains the focus of our ongoing research.

### Intact eIF3 inhibits CreP translation via eIF3-binding elements situated in the 5’ leader of *CreP* mRNA

The Ribo-seq data indicates that GADD34 upregulation in KDs of YLC subunits might be caused not only by elevated mRNA levels but also partly by the GADD34 translational upregulation (Fig. 3d). In addition, our Ribo-seq results from some YLC KDs also suggested a moderate increase in the CreP translation efficiency (Fig. 3c). To elucidate the molecular mechanism underlying the putative translational upregulation of these two phosphatase subunits under conditions of compromised initiation rates, we first examined the association of both *GADD34* and *CreP* mRNAs with actively translating polysomes in eIF3g^KD^ and eIF3m^KD^ (Fig. 6a and b, Source Data Fig. 3-7). In the case of *GADD34*, despite the apparent polysomal run-off in both KDs, we observed a clear association of the *GADD34* mRNA with heavy polysomes in eIF3g^KD^ and, to a lesser extent, also in eIF3m^KD^ compared to the NT control (note that eIF3g^KD^ has more severe polysomal run-off compared to eIF3m^KD^) (Fig. 6a). These findings may reflect specific translational upregulation as well as an unspecific effect of elevated *GADD34* mRNA levels, which were detected to varying degrees in both KDs (Fig. 3d). Strikingly, in the case of *CreP*, the mRNA levels of which remain virtually unchanged (Fig. 3c), we observed a robust association of its mRNA with heavy polysomes especially in the eIF3g^KD^ cells (Fig. 6b). Taking together, these results clearly indicate that, despite the overall impairment of translation, there is still a strong preference for translation of both mRNAs, particularly in the case of *CreP* mRNA in the eIF3g^KD^ cells. Therefore, we posit that the elevated CreP protein expression also contributes to the near-complete depletion of p-eIF2α in eIF3g^KD^.

**Fig. 6.**
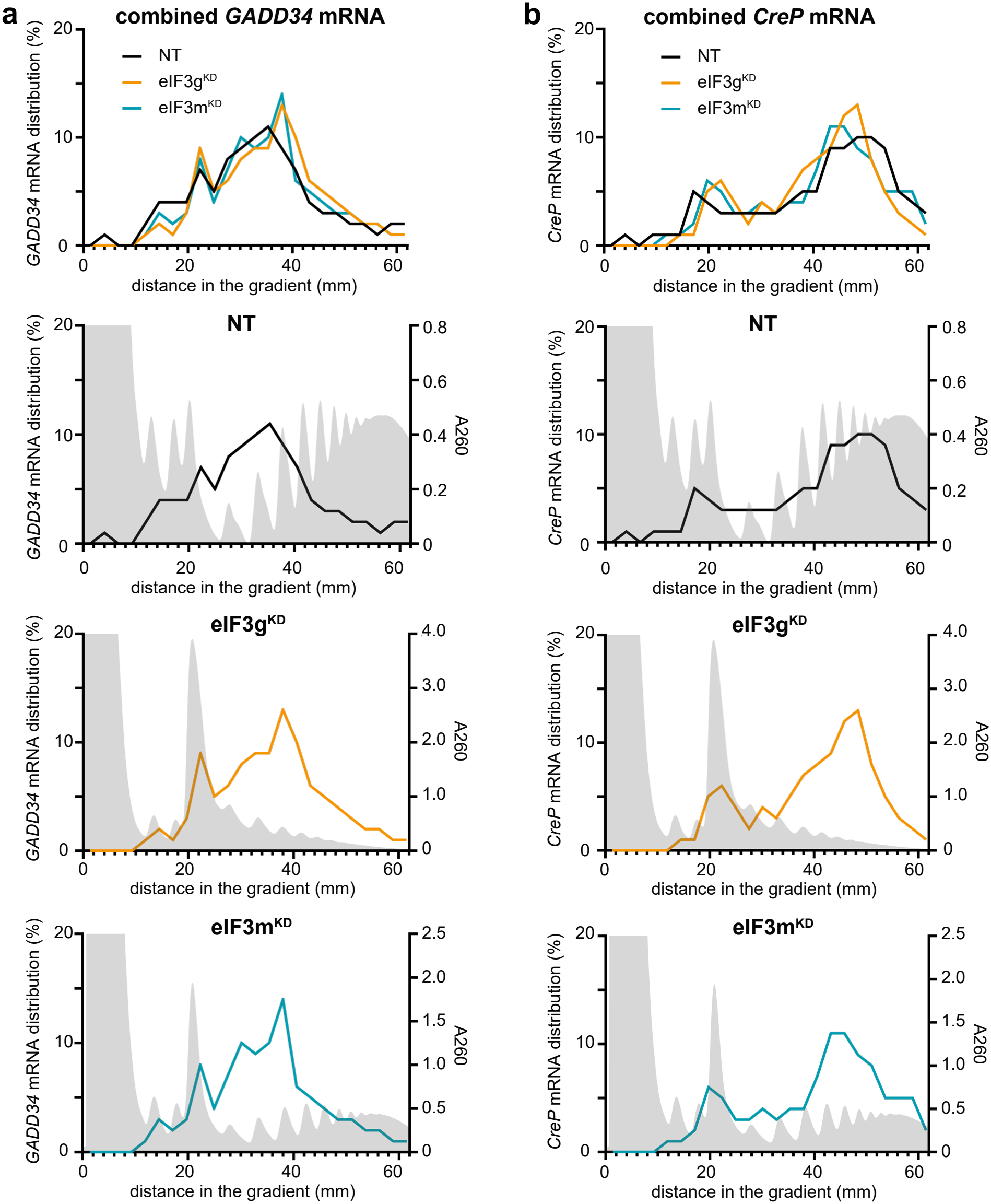
Both *GADD34* and *CreP* mRNAs associate with actively translating polysomes. (**a**) Same as in Fig. 4c only distribution of *GADD34* mRNA is shown. Polysome profiles obtained by monitoring absorbance at 260 nm across 20–60% sucrose gradients are indicated by the grey area. Polysomal distribution of the *GADD34* mRNA in NT, eIF3g^KD^ and eIF3m^KD^ is indicated by the solid line. Representative data from one experiment are shown, experiment was repeated three times with similar results. (**b**) Same as in (a) only the polysomal distribution of the *CreP* mRNA is shown.

Interestingly, both *GADD34* and *CreP* mRNAs contain short uTranslons in their 5’ leaders, within which putative eIF3 binding sites are embedded (Fig. 7a and b)^86^. These sites may have either stimulatory or inhibitory effects on translation efficiency^44^, and therefore the observed alterations in expression of *GADD34* and *CreP* mRNAs could be directly influenced by the integrity – and thus functionality – of the eIF3 holocomplex. To investigate this, we constructed reporter plasmids in which wt 5’ leaders of *GADD34* or *CreP* were placed in front of a *Renilla* luciferase gene and subjected them to the same luciferase reporter assay as described above for *ATF4*, which fully accounts for differences in the overall translational rates (Fig. 7c – d, Source Data Fig. 3-7). Strikingly, expression of the wt CreP reporter increased significantly in eIF3g^KD^ compared to NT, but not in eIF3m^KD^ (Fig. 7c, e; *wt*). Importantly, mutating the putative eIF3-binding sequences (in 3mut) resulted in a similar increase in the CreP reporter translation in the NT cells, as well as in eIF3m^KD^ (albeit not significantly), but not in eIF3g^KD^ (Fig. 7e; *3mut*). These results strongly suggest that eIF3 interacts with these sequences via its core and thus inhibits CreP translation. Therefore, combining eIF3g^KD^ with “3mut” resulted in genetic epistasis. Substituting ATG of both uTranslons with AGG (in ΔuTranslon) then robustly increased CreP reporter expression under all conditions tested, as expected, demonstrating their general inhibitory effect on translation (Fig. 7e; *ΔuTranslon*).

**Fig. 7.**
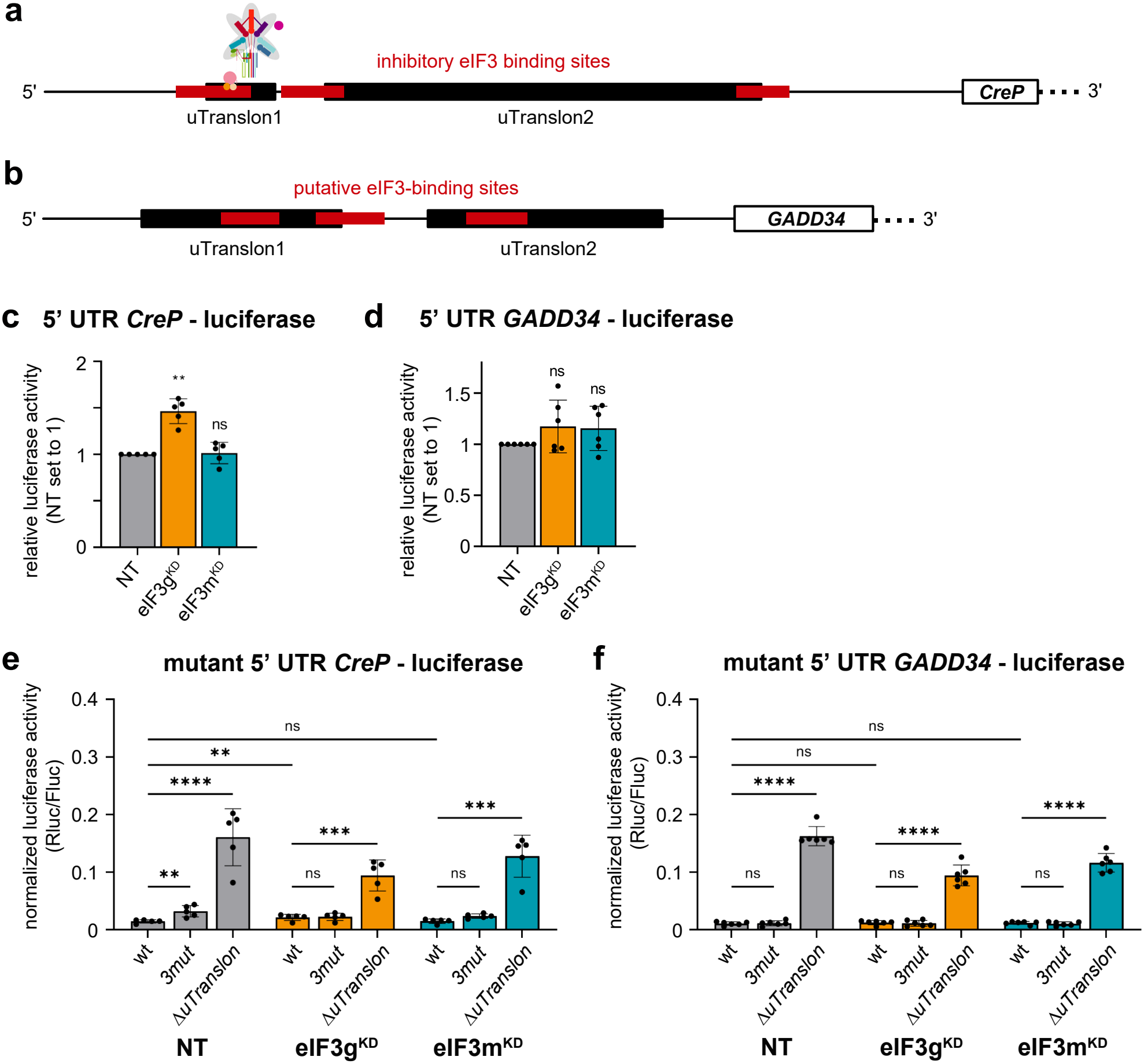
Intact eIF3 inhibits CreP translation via eIF3-binding elements situated in the 5’ leader of *CreP* mRNA. (**a – b**) Schematics depicting regulatory elements (putative eIF3 binding sites and uTranslons) of the *CreP* (A) and *GADD34* (B) mRNAs are shown, with eIF3 binding to the eIF3-binding site of the *CreP* mRNA, as determined in this study (see text for details). (**c – d**) Luciferase reporter analysis of CreP (C) and GADD34 (D) expression in selected eIF3 KDs. The NT, eIF3g^KD^, and eIF3m^KD^ cells were transfected with a reporter carrying both Firefly and Renilla luciferase genes and in which the wild type 5’ leader of *CreP* (ENST00000367188) or *GADD34* (ENST00000200453) was inserted upstream of the Renilla luciferase translon (wt). Measured activity of both luciferases was normalized to their respective mRNA levels and, subsequently, the Renilla activity was expressed as the relative activity to that of Firefly. While normalization to mRNA levels accounts for different transfection efficiency and transcription rates in different eIF3 KD cells, the normalization to Firefly expression accounts for different translation rates. Plots show mean ± SD; NT control was set to 1; dots represent results from individual biological replicates (n ≥ 5). Shapiro-Wilk test was used to test for normal distribution; One sample t-test was used for statistical evaluation (* p < 0.05, ** p < 0.01, *** p < 0.001, ns - not significant). (**e – f**) Same as in (c – d) but in addition to the reporters used therein, two additional reporter variants for each phosphatase subunit, one with the putative eIF3-binding sites mutated (*3mut*), and the other with ATG of both uTranslons mutated to AGG (*ΔuTranslon*) were also used. Plots show mean ± SD. Mixed-effects model followed by a Tukey’s multiple comparisons test was used for statistical evaluation (* p < 0.05, ** p < 0.01, *** p < 0.001, ns - not significant).

In contrast, the wt GADD34 reporter expression remained unaffected by KDs of eIF3g or eIF3m (Fig. 7d, f; *wt*) and mutating the putative eIF3-binding sequences did not alter GADD34 expression either (Fig. 7f; *3mut*). Finally, as was the case with the CreP reporter, mutating the inhibitory uTranslons substantially derepressed the GADD34 reporter expression under all conditions (Fig. 7f; *ΔuTranslon*). Hence, in contrast to the polysomal run-off analyses monitoring the native *GADD34* mRNA (Fig. 6a), our reporter assay did not confirm substantial translational upregulation of GADD34. Therefore, while it is clear that the near-complete depletion of p-eIF2α in the YLC KDs is partly due to translational but not transcriptional upregulation of CreP, it remains to be seen whether the robustly increased GADD34 levels in these cells result from both transcriptional and translational upregulation, or solely from transcriptional upregulation.

## CONCLUDING REMARKS

eIF3 dysfunction has been linked to numerous cellular pathologies, including cancer^36,52^. In this study, we demonstrate that under ER stress, the intact eIF3 core (YLC) is crucial for the rapid onset of the ISR. Disintegration of eIF3 results in the uncontrolled upregulation of eIF2α-specific PP1 phosphatase subunits GADD34 and CreP under non-stress conditions via highly specific mechanisms, which in turn prevent effective upregulation of ATF4 expression. Our findings thus not only provide new insights into the least-studied phase of ISR but also suggest that cells with defective eIF3 are unable to activate stress-protective programs. We propose that this failure most probably underlies the observed pathophysiological processes associated with defective eIF3. This study thus concludes our long-term, comprehensive objective of understanding the functional contributions of individual eIF3 subunits to the transcript-specific translation regulation — a task compounded by the modular nature of eIF3 — and the physiological consequences of the absence of these individual contributions.

## METHODS

### Construction of plasmids

All luciferase reporter plasmids were created by inserting a *Dra*III+*Nhe*I digested genestring (GeneArt String DNA Fragment; Invitrogen) into a *Dra*III+*Nhe*I digested psiCHECK-2 vector (Promega). For the ATF4 reporter, the full 5’ leader of ATF4 (ENST00000674920) and the first 28 amino acids of the ATF4 translon (containing the full length uTranslon2) was inserted upstream of a Renilla luciferase translon, which is in the same frame as the ATF4 translon. For the CreP wt reporter, the full 5’ leader of CreP (ENST00000367188) was fused in frame with a Renilla luciferase translon. For the CreP 3mut reporter, the putative eIF3-binding sites underwent following mutations: CCATGGTGTTGAAGCGTCGA to CCATGGAGCAAAAGTCTCGA, AACCTCCTTCCCCGCCAGGATGG to TCACGCTCTCATCGCCAGGATGG, and ACTCTGTAGGCTTCCTCCGA to ATTCGGTAGAAGTAGCTTGC. For the CreP ΔuTranslon reporter, the ATG in both uTranslons were mutated to AGG. For the GADD34 wt reporter, the full 5’ leader of GADD34 (ENST00000200453) was fused in frame with a Renilla luciferase translon. For the GADD34 3mut reporter, the putative eIF3-binding sites underwent following mutations: GCTTGTCGCCACGGCACTTG to GTCTGTCTCACCGTCAATCG, GATACTCTGAGTTACTCGGAGCC to GTACATCTGAGTTATCCTTGACC, and CCTCCCTAACCGTCCGGACCTG to CTCCACTCAACGTACTGACTCG. For the GADD34 ΔuTranslon reporter, the ATG in both uTranslons were mutated to AGG. Genestrings are listed in Table S1 in Supplementary Information.

### Cell lines, culture conditions, and transfection

HeLa cells were grown at 37°C in a 5% CO_2_ atmosphere in DMEM (Sigma, cat #D6429) supplemented with 10% FBS (Gibco, cat # 10270–106). Cells were grown in Ø 15 cm dishes for Ribosome profiling, Ø 6 cm dishes for Western blot or JESS lysate preparation, and 6-well plates for luciferase measurements. Twenty-four hours after seeding, cells were transfected with the ON-TARGETplus siRNA cocktail system from Dharmacon at a final siRNA concentration of 5 nM. Catalog numbers for all siRNAs used in this study are listed in Table S2 in Supplementary Information. INTERFERin (Polyplus, cat # 101000016) was used as a transfection reagent. 48 h after transfection, cell media was exchanged. Cells were harvested 72 h after transfection at an approximately 80% confluency.

### Ribosome profiling (Ribo-Seq) and RNA-seq library preparation

Library preparation was done as in^51^ with minor changes. In particular, for the mRNA libraries, the growth media was aspirated, and cells were harvested into 5 ml of RNA Blue per Ø 15 cm dish. Total RNA was isolated according to vendor’s instructions. One aliquot was used for control qPCR to evaluate the degree of downregulation of mRNAs encoding individual eIF3 subunits targeted by siRNA. mRNA was isolated from total RNA using the Poly(A)purist MAG kit (Ambion, cat # AM1922), fragmented using RNA Fragmentation Reagents (Ambion, cat # AM8740), and size selected on 15% TBE-Urea PAGE in the range of 50–100 nt. Size selected mRNA was then dephosphorylated and libraries were prepared using the SMARTer smRNA-Seq Kit (TAKARA, cat # 635029) according to vendor’s instructions. mRNA libraries were subsequently sequenced on NovaSeq6000 (Illumina) with the 150 nt read length.

For the footprint (FP) libraries, cycloheximide was added to a final concentration of 100 μg/ml 1 min prior to harvesting. Cells were washed with ice cold 1x PBS and lysed on the dish in buffer A (10 mM HEPES [pH 7.5], 62.5 mM KCl, 10 mM MgCl_2_) supplemented with 1 mM DTT, 1 mM PMSF, 1 μg/ml Aprotinin, 1 μg/ml Leupeptin, 1 μg/ml Pepstatin, Complete Mini EDTA-free [Roche, cat # 11836170001] – 1 tablet/5 ml, 1% Triton X-100 and 100 μg/ml Cycloheximide. The resulting lysate was collected and cleared by centrifugation. Aliquots of 12 or 5 absorbance units (AU) OD_260_ of lysate were flash frozen in liquid nitrogen and used for footprint isolation, or control polysome profile respectively. An aliquot of 200 µg total protein was taken for a control western blotting experiment to monitor successful downregulation of siRNA targeted eIF3 subunits. If the lysates exhibited sufficient downregulation in the control qPCR and western blotting experiments, and the control polysome profile looked as expected^33,34^ one aliquot of 12 AU OD_260_ was thawed on ice and digested with 6 μl RNAseI (Ambion, cat # AM2295) for 30 min at 24°C with mild shaking (300 rpm). RNAseI was inactivated with SuperaseIN (Ambion, cat #AM2696). The 80S ribosomes were separated by high-velocity sedimentation through a 7% to 30% sucrose gradient at 39,000 rpm for 3.5 h using the SW41Ti rotor. The gradients were scanned at 260 nm to visualize the ribosomal species and fractions containing 80S ribosomes were collected and mixed with RNA Blue (TopBio, cat # R013). RNA was isolated according to vendor’s instructions. The FP RNA was size selected on 15% TBE-Urea PAGE (Biorad, cat # 3540092) in the range of 20–40 nt, and size selected FPs were dephosphorylated. rRNA depletion was performed using the in house designed biotinylated oligonucleotides listed in Table S3 in Supplementary Information. FP libraries were prepared using SMARTer smRNA-Seq Kit (TAKARA, cat # 635029) and sequenced on NovaSeq6000 (Illumina) with the 150 nt read length.

### Analysis of sequencing data

Analysis of sequencing data was carried out as described previously^51^. In particular, the first 3 nucleotides from the 5’ end were removed, and a poly(A) sequence (10xA) was trimmed from the 3’ end. Reads shorter than 15 nt were discarded. For the FP libraries, reads longer than 45 nt were also discarded. rRNA and tRNA reads were discarded after alignment with Bowtie2^87^. The remaining reads were aligned to the genome and the transcriptome by the STAR aligner^88^. Differential expression analysis was performed by DESeq2^54^. The enrichment of the differentially translated transcripts in the KEGG pathways^89^ was analyzed using clusterProfiler^90^. For the FP coverage plot of the ATF4 mRNA, MANE transcript (ENST00000674920) was used. Reads were counted for each position using Samtools and a custom script read_counts and normalized to number of read counts over all positions of the transcript. Weighted counts of biological replicates were further used to compute the average read counts for each sample. Graphs were smoothened based on read length. All used custom scripts are available on https://github.com/cas-bioinf/RibosomeProfiling.

### MEME motif search

Motifs of 6–15 nt were identified with MEME v. 5.5.5^91^ with the differential enrichment objective function (-objfun de) and the any-number-of-repetitions site model (-mod anr); up to 10 motifs were reported per run (-nmotifs 10), widths were restricted to 6–15 nt (-minw 6 -maxw 15) and a second-order Markov background model was estimated from the primary sequences (-markov_order 2); all other parameters were left at their default values. The primary sequences were the 5′ leaders of MANE Select transcripts of genes with up-regulated ΔTE; genes with down-regulated ΔTE were analysed in a separate run. The 5′ leaders of the remaining genes that were neither up- nor down-regulated were supplied as control sequences (-neg), identically in both runs. The reported motifs were subsequently filtered on E-value ≤ 0.05. Motifs were searched on the given strand only and no repeat masking was applied.

### Western blotting

Cells were washed with ice cold 1x PBS and lysed in RIPA buffer (50 mM Tris [pH 7.5], 150 mM NaCl, 1% NP-40, 0.5% deoxycholate, 0.1% SDS, 2 mM EDTA, Complete Mini EDTA-free [Roche, cat # 11836170001] – 1 tablet/5 ml) on the dish. Samples were resolved using SDS-PAGE on a 4-20% Criterion TGX Precast Midi Protein Gel followed by western blotting. All primary antibodies used in this study are listed in Table S4 in Supplementary Information. The signal was developed using SuperSignal West Femto Maximum Sensitivity Substrate (Thermo Fisher Scientific, cat # 34096) and detected in a G-Box imager (Syngene) using a series of gradually increasing exposure times.

### RNA isolation, reverse transcription, and qPCR

Total RNA was isolated using the RNA Blue reagent (TopBio, cat # R013) 72 h post-transfection according to the vendor’s instructions. After the DNase I digestion (NEB, cat # M0303L), cDNA was synthesized from 500 ng RNA using the High-Capacity cDNA Reverse Transcription Kit (Applied Biosystems, #4368813). qPCR was performed in triplicates using 5×HOT FIREPol EvaGreen qPCR Mix Plus (Solis BioDyne # 08-25-00020). The obtained data were normalized to the mRNA levels of ALAS1 and NONO and a non-transfected control. All qPCR primers are listed in Table S5 in Supplementary Information.

### Jess™ Simple western (SW) assay (Protein Simple)

Cells were washed with ice cold 1x PBS and lysed in RIPA buffer (50 mM Tris [pH 7.5], 150 mM NaCl, 1% NP-40, 0.5% deoxycholate, 0.1% SDS, 2 mM EDTA, Complete Mini EDTA-free [Roche, cat # 11836170001] – 1 tablet/5 ml, PhosSTOP [Roche, cat # 04906837001]) on the dish. Samples were measured as described previously ^92^. All primary antibodies used in this study are listed in Table S4 in Supplementary Information

### Polysomal gradient analysis

The cell lysates were prepared as described for the Ribosome profiling. One aliquot of 12 AU OD_260_ was thawed on ice and separated by high-velocity sedimentation through a 20% to 60% sucrose gradient at 39,000 rpm for 2.5 h using the SW41Ti rotor. The gradients were scanned at 260 nm to visualize the ribosomal species. A total of 30 fractions were collected and mixed with 1 ml of the RNA blue each. To account for potential loss of material during RNA isolation, SPIKE RNA (*S.cerevisiae* RPL41a) was added to each fraction prior to RNA isolation. Total RNA from the first 24 fractions was isolated as described above. Same volume of DNAse I treated RNA from each fraction was used for cDNA synthesis. qPCR was performed in triplicates using 5×HOT FIREPol EvaGreen qPCR Mix Plus (Solis BioDyne # 08-25-00020). The obtained data was normalized to the SPIKE RNA. All qPCR primers are listed in Table S5 in Supplementary Information.

### Luciferase assay

The cells were seeded onto 6-well plates and, after 24 h, transfected with siRNA as described above. 24 h after siRNA transfection, the medium was exchanged. 48 h after siRNA transfection, the cells were transfected with 1 µg of a given reporter plasmid using TurboFect (Thermo Scientific; catalog no. R0531). 24 h after the reporter plasmid transfection, the medium was removed and the cells were lysed in 1xGlo lysis buffer (Promega). The lysates were divided into two parts. One part was used for measurement of the luciferase activity with Dual-Glo™ Luciferase Assay (Promega). The other part was mixed with RNA Blue and used for RNA isolation and RT-qPCR to determine the mRNA levels of Renilla and Firefly for normalization purposes. To account for potential loss of material during RNA isolation, SPIKE RNA (*S.cerevisiae* RPL41a) was added to each sample prior to the RNA isolation step. Contaminating DNA was removed by the Turbo-DNAse, which was subsequently inactivated by the TURBO DNA-free™ Kit (Invitrogen # AM1907). Reverse transcription was performed using the High-Capacity cDNA Reverse Transcription Kit (Applied Biosystems; # 4368814). Same volume of RNA from each sample was used for reverse transcription. The levels of Firefly luciferase and Renilla luciferase mRNAs, as well as the SPIKE mRNA were measured by qPCR in triplicates. Firefly and Renilla luciferase mRNA levels were first normalized to SPIKE. SPIKE normalized mRNA levels of individual luciferases were then used for the normalization of the luminiscence signal, in order to account for variability in plasmid transfection and transcription efficiency and therefore to isolate the effect of translational regulation. Finally, to account for differences in general translation efficiencies between NT and eIF3KD cells, mRNA-level normalized Renilla activity was expressed as a ratio to the mRNA-level normalized Firefly activity. All qPCR primers are listed in Table S5 in Supplementary Information.

### Quantification and Statistical analysis

All plots, quantifications and statistical analyses were carried out in GraphPad Prism 8.4.3. The statistical method used for each experiment is described in the corresponding figure legend.

### Reporting summary

Further information on research design is available in the Nature Portfolio Reporting Summary linked to this article.

## DATA AVAILABILITY

Plasmids, antibodies, and cell lines generated in this study are available from the corresponding author upon reasonable request and completion of a material transfer agreement. Supplementary Excel File 1, Source Data Fig. 3-7, and Raw Data Fig. 5 and S1 (uncropped gels for the corresponding Figures) are provided in this paper. The high-throughput sequencing datasets were deposited into the ArrayExpress collection in BioStudies under the accession numbers: E-MTAB-18034 (Ribo-seq) and E-MTAB-18033 (RNA-seq); access it through: https://www.ebi.ac.uk/biostudies/arrayexpress/studies/E-MTAB-18033?key=6d5b5258-b7ca-4ec8-9b67-11f338a15f82. All custom computer codes and scripts that were wrote for this project are publicly available on https://github.com/cas-bioinf/RibosomeProfiling.

## AUTHOR CONTRIBUTIONS

K.F., A.H. and L.S.V. conceived the study and designed the research. K.F., A.H., J.J., R.C., and S.P. performed the experiments and analyzed the data. K.F., A.H. and L.S.V. interpreted the data. K.F. and L.S.V. wrote the manuscript. L.S.V. administered and supervised the project.

## ACKNOWLEDGEMENTS AND FUNDING

We thank all members of our laboratory for fruitful discussions and helpful comments on the manuscript. This work was supported by the Czech Science Foundation grant 26-21035S, the Praemium Academiae grant provided by the Czech Academy of Sciences, and CZ.02.01.01/00/22_008/0004575 RNA for therapy by ERDF and MEYS (all to LSV), and by the Charles University, project GA UK No. 222423 (to K.F.). The work was also supported by ELIXIR CZ research infrastructure project (MEYS Grant No: LM2023055) including access to computing and storage facilities. Computational resources were provided by the e-INFRA CZ project (ID:90254), supported by the Ministry of Education, Youth and Sports of the Czech Republic.

## COMPETING INTEREST

The authors declare no competing interests.

## ADDITIONAL INFORMATION

### Supplementary information

The online version contains supplementary material available at …

**Correspondence** and requests for materials should be addressed to Leos Shivaya Valasek.

## Notes

### Competing Interest Statement

The authors have declared no competing interest.

## REFERENCES

1. Dever, T. E., Ivanov, I. P. & Hinnebusch, A. G. Translational regulation by uORFs and start codon selection stringency. Genes Dev. 37, 474–489 (2023).

2. Valášek, L. S. ’Ribozoomin’-Translation Initiation from the Perspective of the Ribosome-Bound Eukaryotic Initiation Factors (eIFs). Current Protein and Peptide Science vol. 13 (2012).

3. Valášek, L. S. et al. Embraced by eIF3: Structural and functional insights into the roles of eIF3 across the translation cycle. Nucleic Acids Res. 45, 10948–10968 (2017).

4. 4. Hinnebusch, A. G. Structural Insights into the Mechanism of Scanning and Start Codon Recognition in Eukaryotic Translation Initiation. Trends in Biochemical Sciences vol. 42 589–611 Preprint at 10.1016/j.tibs.2017.03.004 (2017).

5. Hinnebusch, A. G. The scanning mechanism of eukaryotic translation initiation. Annu. Rev. Biochem. 83, 779–812 (2014).

6. Young, S. K. & Wek, R. C. Upstream open reading frames differentially regulate genespecific translation in the integrated stress response. Journal of Biological Chemistry 291, 16927–16935 (2016).

7. Gunišová, S., Hronová, V., Mohammad, M. P., Hinnebusch, A. G. & Valášek, L. S. Please do not recycle! Translation reinitiation in microbes and higher eukaryotes. FEMS Microbiol. Rev. 42, 165–192 (2018).

8. Pakos-Zebrucka, K., et al. The integrated stress response. The EMBO Reports 17, 1374–1395 (2016).

9. Kalinin, A., Zubkova, E. & Menshikov, M. Integrated Stress Response (ISR) Pathway: Unraveling Its Role in Cellular Senescence. Int. J. Mol. Sci. 24, (2023).

10. Neill, G. & Masson, G. R. A stay of execution: ATF4 regulation and potential outcomes for the integrated stress response. Front. Mol. Neurosci. 16, (2023).

11. Costa-Mattioli, M. & Walter, P. The integrated stress response: From mechanism to disease. Science 368, (2020).

12. Wek, R. C., Anthony, T. G. & Staschke, K. A. Surviving and Adapting to Stress: Translational Control and the Integrated Stress Response. Antioxid. Redox Signal. 39, 351–373 (2023).

13. Vattem, K. M. & Wek, R. C. Reinitiation involving upstream ORFs regulates ATF4 mRNA translation in mammalian cells. PNAS 101, 11269–11274 (2004).

14. Smirnova, A. M. et al. Stem-loop-induced ribosome queuing in the uORF2/ATF4 overlap fine-tunes stress-induced human ATF4 translational control. Cell Rep. 43, (2024).

15. Lu, P. D., Harding, H. P. & Ron, D. Translation reinitiation at alternative open reading frames regulates gene expression in an integrated stress response. Journal of Cell Biology 167, 27–33 (2004).

16. Świrski, M. I., et al. Translon: a single term for translated regions. Nat. Methods 22, 2002–2006 (2025).

17. Rendleman, J. et al. Elongationless start–stop elements are stress-resilient translation gates that are more repressive than uTranslons. Nucleic Acids Res. 54, (2026).

18. Hetz, C. & Papa, F. R. The Unfolded Protein Response and Cell Fate Control. Mol. Cell 69, 169–181 (2018).

19. Han, J. et al. ER-stress-induced transcriptional regulation increases protein synthesis leading to cell death. Nat. Cell Biol. 15, 481–490 (2013).

20. Oakes, S. A. & Papa, F. R. The role of endoplasmic reticulum stress in human pathology. Annual Review of Pathology: Mechanisms of Disease 10, 173–194 (2015).

21. Hetz, C., Zhang, K. & Kaufman, R. J. Mechanisms, regulation and functions of the unfolded protein response. Nat. Rev. Mol. Cell Biol. 21, 421–438 (2020).

22. Jousse, C. et al. Inhibition of a constitutive translation initiation factor 2α phosphatase, CReP, promotes survival of stressed cells. Journal of Cell Biology 163, 767–775 (2003).

23. Novoa, I. et al. Feedback Inhibition of the Unfolded Protein Response by GADD34-mediated Dephosphorylation of eIF2. J. Cell Biol. 153, 4196–4203 (2001).

24. De Miguel, C. et al. Termination of the integrated stress response. Science (1979). 391, (2026).

25. Shu, X. E., Mao, Y., Jia, L. & Qian, S. B. Dynamic eIF3a O-GlcNAcylation controls translation reinitiation during nutrient stress. Nat. Chem. Biol. 18, 134–141 (2022).

26. Hronová, V. et al. Does eIF3 promote reinitiation after translation of short upstream ORFs also in mammalian cells? RNA Biol. 14, 1660–1667 (2017).

27. Wagner, S. et al. Selective Translation Complex Profiling Reveals Staged Initiation and Co-translational Assembly of Initiation Factor Complexes. Mol. Cell 79, 546–560.e7 (2020).

28. Roiuk, M., Neff, M. & Teleman, A. A. eIF4E-independent translation is largely eIF3d-dependent. Nat. Commun. 15, (2024).

29. Guan, B. J. et al. A Unique ISR Program Determines Cellular Responses to Chronic Stress. Mol. Cell 68, 885–900.e6 (2017).

30. Mukhopadhyay, S., Amodeo, M. E. & Lee, A. S. Y. eIF3d controls the persistent integrated stress response. Mol. Cell 83, 3303–3313.e6 (2023).

31. Herrmannová, A. et al. Adapted formaldehyde gradient cross-linking protocol implicates human eIF3d and eIF3c, k and l subunits in the 43S and 48S pre-initiation complex assembly, respectively. Nucleic Acids Res. 48, 1969–1984 (2020).

32. Smith, M. D. et al. Assembly of eIF3 Mediated by Mutually Dependent Subunit Insertion. Structure 24, 886–896 (2016).

33. Wagner, S., Herrmannová, A., Šikrová, D. & Valášek, L. S. Human eIF3b and eIF3a serve as the nucleation core for the assembly of eIF3 into two interconnected modules: The yeast-like core and the octamer. Nucleic Acids Res. 44, 10772–10788 (2016).

34. Wagner, S., Herrmannová, A., Malík, R., Peclinovská, L. & Valášek, L. S. Functional and Biochemical Characterization of Human Eukaryotic Translation Initiation Factor 3 in Living Cells. Mol. Cell. Biol. 34, 3041–3052 (2014).

35. Zhou, M. et al. Mass spectrometry reveals modularity and a complete subunit interaction map of the eukaryotic translation factor eIF3. PNAS 105, 18139–18144 (2008).

36. Wolf, D. A., Lin, Y., Duan, H. & Cheng, Y. EIF-Three to Tango: Emerging functions of translation initiation factor eIF3 in protein synthesis and disease. J. Mol. Cell Biol. 12, 403–409 (2020).

37. Blazie, S. M., Takayanagi-Kiya, S., McCulloch, K. A. & Jin, Y. Eukaryotic initiation factor EIF-3.G augments mRNA translation efficiency to regulate neuronal activity. Elife 10, (2021).

38. de la Parra, C. et al. A widespread alternate form of cap-dependent mRNA translation initiation. Nat. Commun. 9, (2018).

39. De Silva, D. et al. Robust T cell activation requires an eIF3-driven burst in T cell receptor translation. Elife 10, (2021).

40. Duan, H. et al. eIF3 mRNA selectivity profiling reveals eIF3k as a cancer-relevant regulator of ribosome content. EMBO J. 42, (2023).

41. Fujii, K. et al. Controlling tissue patterning by translational regulation of signaling transcripts through the core translation factor eIF3c. Dev. Cell 56, 2928–2937.e9 (2021).

42. Han, B. et al. 5’ UTR-mediated retention of eIF3 on 80S ribosomes promotes co-translational folding of ER membrane proteins. Cell Rep. 44, 116662 (2025).

43. Lamper, A. M., Fleming, R. H., Ladd, K. M. & Lee, A. S. Y. A phosphorylation-regulated eIF3d translation switch mediates cellular adaptation to metabolic stress. Science (1979). 370, 853–856 (2020).

44. Lee, A. S. Y., Kranzusch, P. J. & Cate, J. H. D. EIF3 targets cell-proliferation messenger RNAs for translational activation or repression. Nature 522, 111–114 (2015).

45. Lee, A. S. Y., Kranzusch, P. J., Doudna, J. A. & Cate, J. H. D. EIF3d is an mRNA cap-binding protein that is required for specialized translation initiation. Nature 536, 96–99 (2016).

46. Meyer, K. D. et al. 5′ UTR m6A Promotes Cap-Independent Translation. Cell 163, 999–1010 (2015).

47. Pulos-Holmes, M. C. et al. Repression of ferritin light chain translation by human eIF3. Elife 8, (2019).

48. Quartey, J. N. K. & Goss, D. J. eIF3d and eIF4G2 mediate an alternative mechanism of cap-dependent but eIF4E-independent translation initiation. Journal of Biological Chemistry 301, (2025).

49. Santasusagna, S. et al. Master Transcription Factor Reprogramming Unleashes Selective Translation Promoting Castration Resistance and Immune Evasion in Lethal Prostate Cancer. Cancer Discov. 13, 2584–2609 (2023).

50. Shah, M. et al. A Transcript-Specific eIF3 Complex Mediates Global Translational Control of Energy Metabolism. Cell Rep. 16, 1891–1902 (2016).

51. Herrmannová, A. et al. Perturbations in eIF3 subunit stoichiometry alter expression of ribosomal proteins and key components of the MAPK signaling pathways. Elife 13, (2024).

52. Gomes-Duarte, A., Lacerda, R., Menezes, J. & Romão, L. eIF3: a factor for human health and disease. RNA Biol. 15, 26–34 (2018).

53. Ingolia, N. T., Ghaemmaghami, S., Newman, J. R. S. & Weissman, J. S. Genome-wide analysis in vivo of translation with nucleotide resolution using ribosome profiling. Science (1979). 324, 218–223 (2009).

54. Love, M. I., Huber, W. & Anders, S. Moderated estimation of fold change and dispersion for RNA-seq data with DESeq2. Genome Biol. 15, (2014).

55. Cuchalová, L. et al. The RNA Recognition Motif of Eukaryotic Translation Initiation Factor 3g (eIF3g) Is Required for Resumption of Scanning of Posttermination Ribosomes for Reinitiation on GCN4 and Together with eIF3i Stimulates Linear Scanning. Mol. Cell. Biol. 30, 4671–4686 (2010).

56. Querido, J. B. et al. Structure of a human 48S translational initiation complex. Science (1979). 369, 1220–1227 (2020).

57. Kato, H. et al. eIF3g binding to GUCG boxes located in mRNA coding regions enhances translation of mild heat shock response genes in the yeast Saccharomyces cerevisiae. Nucleic Acids Res. 54, (2026).

58. Aranda-Abreu, G. E. et al. The Molecular Architecture of Neurodegeneration: An Integrative Overview of Convergent Mechanisms. NeuroSci 7, 7 (2026).

59. Gan, L., Cookson, M. R., Petrucelli, L. & La Spada, A. R. Converging pathways in neurodegeneration, from genetics to mechanisms. Nat. Neurosci. 21, 1300–1309 (2018).

60. Hetz, C. & Saxena, S. ER stress and the unfolded protein response in neurodegeneration. Nat. Rev. Neurol. 13, 477–491 (2017).

61. Hughes, D. & Mallucci, G. R. The unfolded protein response in neurodegenerative disorders – therapeutic modulation of the PERK pathway. FEBS Journal 286, 342–355 (2019).

62. Labunskyy, V. M., Hatfield, D. L. & Gladyshev, V. N. Selenoproteins: Molecular pathways and physiological roles. Physiol. Rev. 94, 739–777 (2014).

63. Beznosková, P., Wagner, S., Jansen, M. E., Von Der Haar, T. & Valášek, L. S. Translation initiation factor eIF3 promotes programmed stop codon readthrough. Nucleic Acids Res. 43, 5099–5111 (2015).

64. Shuvalova, E. et al. Eukaryotic initiation factor eIF3 facilitates loading of eukaryotic release factor eRF1 or suppressor tRNA to the ribosome. Nucleic Acids Res. 54, (2026).

65. Beznosková, P. et al. Translation Initiation Factors eIF3 and HCR1 Control Translation Termination and Stop Codon Read-Through in Yeast Cells. PLoS Genet. 9, (2013).

66. Seyedali, A. & Berry, M. J. Nonsense-mediated decay factors are involved in the regulation of selenoprotein mRNA levels during selenium deficiency. RNA 20, 1248–1256 (2014).

67. Zupanic, A., Meplan, C., Huguenin, G. V. B., Hesketh, J. E. & Shanley, D. P. Modeling and gene knockdown to assess the contribution of nonsense-mediated decay, premature termination, and selenocysteine insertion to the selenoprotein hierarchy. RNA 22, 1076–1084 (2016).

68. Choe, J. et al. Translation initiation on mRNAs bound by nuclear cap-binding protein complex CBP80/20 requires interaction between CBP80/20-dependent translation initiation factor and eukaryotic translation initiation factor 3g. Journal of Biological Chemistry 287, 18500–18509 (2012).

69. Ebner, M., Fröhlich, F. & Haucke, V. Mechanisms and functions of lysosomal lipid homeostasis. Cell Chem. Biol. 32, 392–407 (2025).

70. Saftig, P. & Puertollano, R. How Lysosomes Sense, Integrate, and Cope with Stress. Trends Biochem. Sci. 46, 97–112 (2021).

71. Mohammad, M. P., Pondelícková, V. M., Zeman, J., Gunisová, S. & Valásek, L. S. In vivo evidence that eIF3 stays bound to ribosomes elongating and terminating on short upstream ORFs to promote reinitiation. Nucleic Acids Res. 45, 2658–2674 (2017).

72. Szamecz, B. et al. eIF3a cooperates with sequences 5′ of uORF1 to promote resumption of scanning by post-termination ribosomes for reinitiation on GCN4 mRNA. Genes Dev. 22, 2414–2425 (2008).

73. Gillen, S. L., Waldron, J. A. & Bushell, M. Codon optimality in cancer. Oncogene 40, 6309–6320 (2021).

74. Gingold, H. et al. A dual program for translation regulation in cellular proliferation and differentiation. Cell 158, 1281–1292 (2014).

75. Hia, F. et al. Codon bias confers stability to human mRNAs. EMBO Rep. 20, e48220 (2019).

76. Bravo-Jimenez, M. A., Sharma, S. & Karimi-Abdolrezaee, S. The integrated stress response in neurodegenerative diseases. Mol. Neurodegener. 20, 20 (2025).

77. Das, I. et al. Preventing proteostasis diseases by selective inhibition of a phosphatase regulatory subunit. Science (1979). 348, (2015).

78. Krzyzosiak, A. et al. Target-Based Discovery of an Inhibitor of the Regulatory Phosphatase PPP1R15B. Cell 174, 1216–1228.e19 (2018).

79. Ma, Y. & Hendershot, L. M. Delineation of a negative feedback regulatory loop that controls protein translation during endoplasmic reticulum stress. Journal of Biological Chemistry 278, 34864–34873 (2003).

80. Chen, C. W. et al. Plasticity of the mammalian integrated stress response. Nature 641, 1319–1328 (2025).

81. Dey, S. et al. Both transcriptional regulation and translational control of ATF4 are central to the integrated stress response. Journal of Biological Chemistry 285, 33165–33174 (2010).

82. Harding, H. P. et al. Regulated Translation Initiation Controls Stress-Induced Gene Expression in Mammalian Cells. Mol. Cell 6, 1099–1108 (2000).

83. Schneider, K. et al. Protein Stability Buffers the Cost of Translation Attenuation following eIF2α Phosphorylation. Cell Rep. 32, (2020).

84. Guo, J., Cheng, J., North, B. J. & Wei, W. Functional analyses of major cancer-related signaling pathways in Alzheimer’s disease etiology. Biochim. Biophys. Acta Rev. Cancer 1868, 341–358 (2017).

85. Napolitano, G. & Ballabio, A. TFEB at a glance. J. Cell Sci. 129, 2475–2481 (2016).

86. Zhao, W. et al. POSTAR3: An updated platform for exploring post-transcriptional regulation coordinated by RNA-binding proteins. Nucleic Acids Res. 50, D287–D294 (2022).

87. Langmead, B. & Salzberg, S. L. Fast gapped-read alignment with Bowtie 2. Nat. Methods 9, 357–359 (2012).

88. Dobin, A. et al. STAR: Ultrafast universal RNA-seq aligner. Bioinformatics 29, 15–21 (2013).

89. Kanehisa, M., Sato, Y. & Kawashima, M. KEGG mapping tools for uncovering hidden features in biological data. Protein Science 31, 47–53 (2022).

90. Yu, G., Wang, L. G., Han, Y. & He, Q. Y. ClusterProfiler: An R package for comparing biological themes among gene clusters. OMICS 16, 284–287 (2012).

91. Bailey, T. L. & Elkan, C. Fitting a mixture model by expectation maximization to discover motifs in biopolymers. Proc. Int. Conf. Intell. Syst. Mol. Biol. 2, 28–36 (1994).

92. Smirnova, A. M., Herrmannová, A. & Valášek, L. S. Protocol for detecting and quantifying hATF4-HA in non-stress versus stress conditions using automated and quantitative Jess western blotting. STAR Protoc. 5, (2024).

93. Conway, J. R., Lex, A. & Gehlenborg, N. UpSetR: An R package for the visualization of intersecting sets and their properties. Bioinformatics 33, 2938–2940 (2017).

