## Supplementary material for "Disintegrated eIF3 boosts GADD34 and CreP expression blunting stress-induced ATF4 upregulation via reduced basal levels of eIF2α phosphorylation": supp figures


#### SUPPLEMENTARY INFORMATION

##### SUPPLEMENTARY FIGURES AND FIGURE LEGENDS

**a**

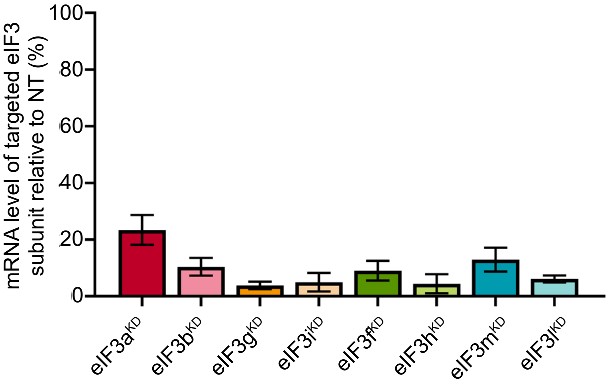

mRNA level of targeted eIF3 subunit relative to NT (%)
100
80
60
40
20
0
$eIF3a^{KD}$
$eIF3b^{KD}$
$eIF3g^{KD}$
$eIF3i^{KD}$
$eIF3f^{KD}$
$eIF3h^{KD}$
$eIF3m^{KD}$
$eIF3l^{KD}$


**b**

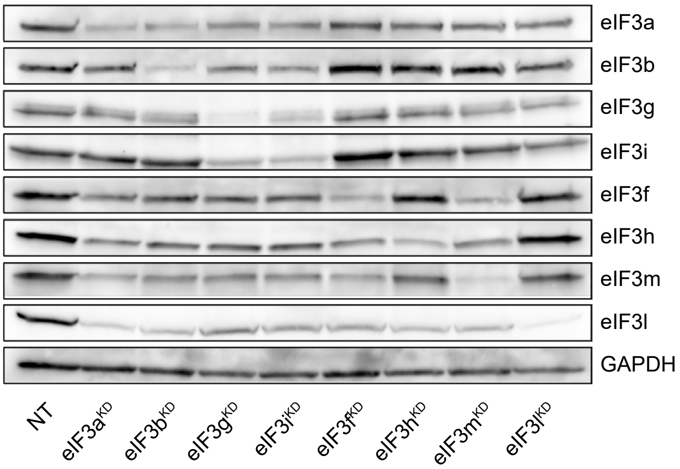

eIF3a
eIF3b
eIF3g
eIF3i
eIF3f
eIF3h
eIF3m
eIF3l
GAPDH
NT
$eIF3a^{KD}$
$eIF3b^{KD}$
$eIF3g^{KD}$
$eIF3i^{KD}$
$eIF3f^{KD}$
$eIF3h^{KD}$
$eIF3m^{KD}$
$eIF3l^{KD}$


**c**

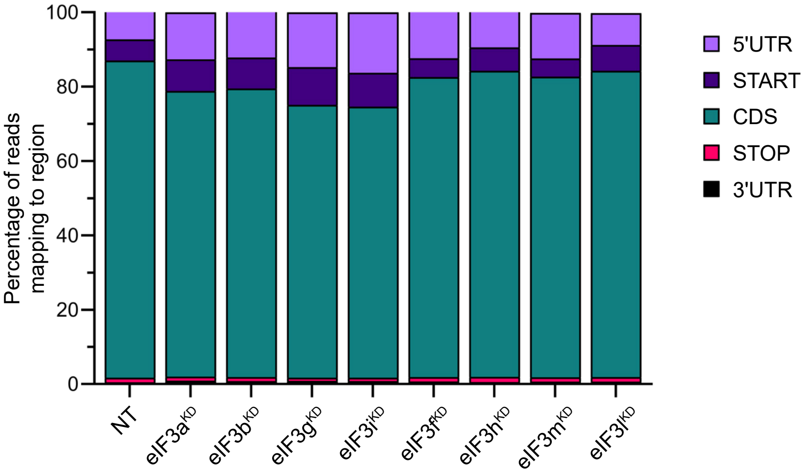

Percentage of reads mapping to region
100
80
60
40
20
0
NT
$eIF3a^{KD}$
$eIF3b^{KD}$
$eIF3g^{KD}$
$eIF3i^{KD}$
$eIF3f^{KD}$
$eIF3h^{KD}$
$eIF3m^{KD}$
$eIF3l^{KD}$
5'UTR
START
CDS
STOP
3'UTR


**d**

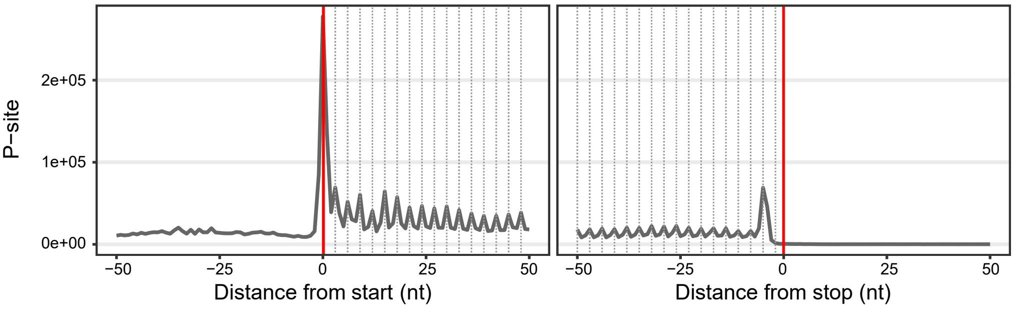

P−site
2e+05
1e+05
0e+00
−50
−25
0
25
50
Distance from start (nt)
−50
−25
0
25
50
Distance from stop (nt)


**e**

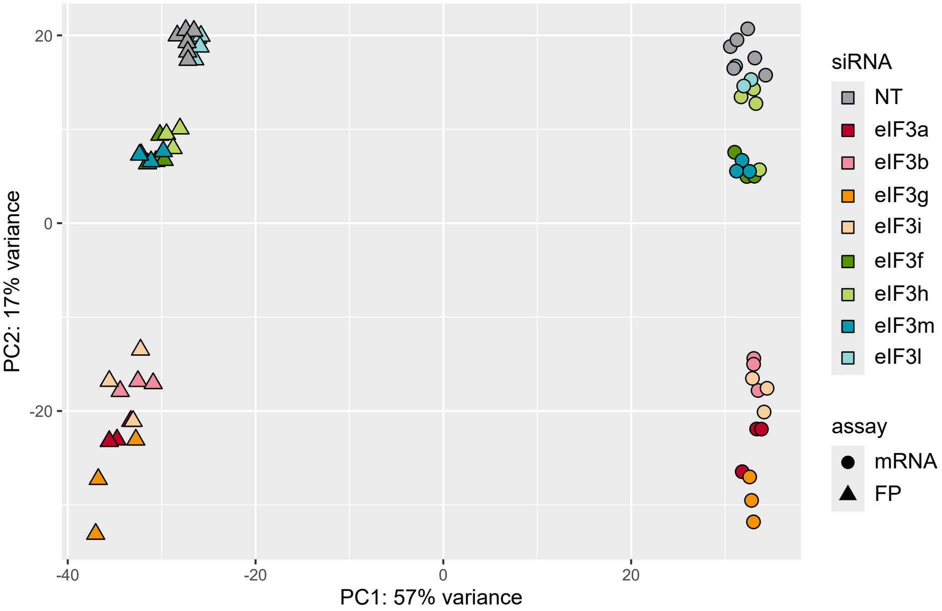

PC2: 17% variance
20
0
-20
-40
-20
0
20
PC1: 57% variance
siRNA
NT
eIF3a
eIF3b
eIF3g
eIF3i
eIF3f
eIF3h
eIF3m
eIF3l
assay
mRNA
FP

**Figure S1. Ribo-seq analysis of siRNA-mediated knock downs of selected eIF3 subunits.**

(A) Relative mRNA levels of selected eIF3 subunits normalized to ALAS1 and NT in all replicates used for RNA-Seq and Ribo-Seq library preparations. Plots show mean ± SD, NT control = 100%.

(B) Downregulation of selected eIF3 subunits targeted by siRNA was determined by Western blotting with GAPDH used as a loading control.

(C) Fraction of reads in different transcript features.

(D) A representative meta-profile showing the periodicity of ribosomes along the transcripts at the genome-wide scale. The metaprofiles are based on the P-site identification obtained by using riboWaltz[1]. The “FP_nt_5” sample is shown.

(E) Principal component analysis of read count per gene of the RNA-Seq and Ribo-Seq libraries.

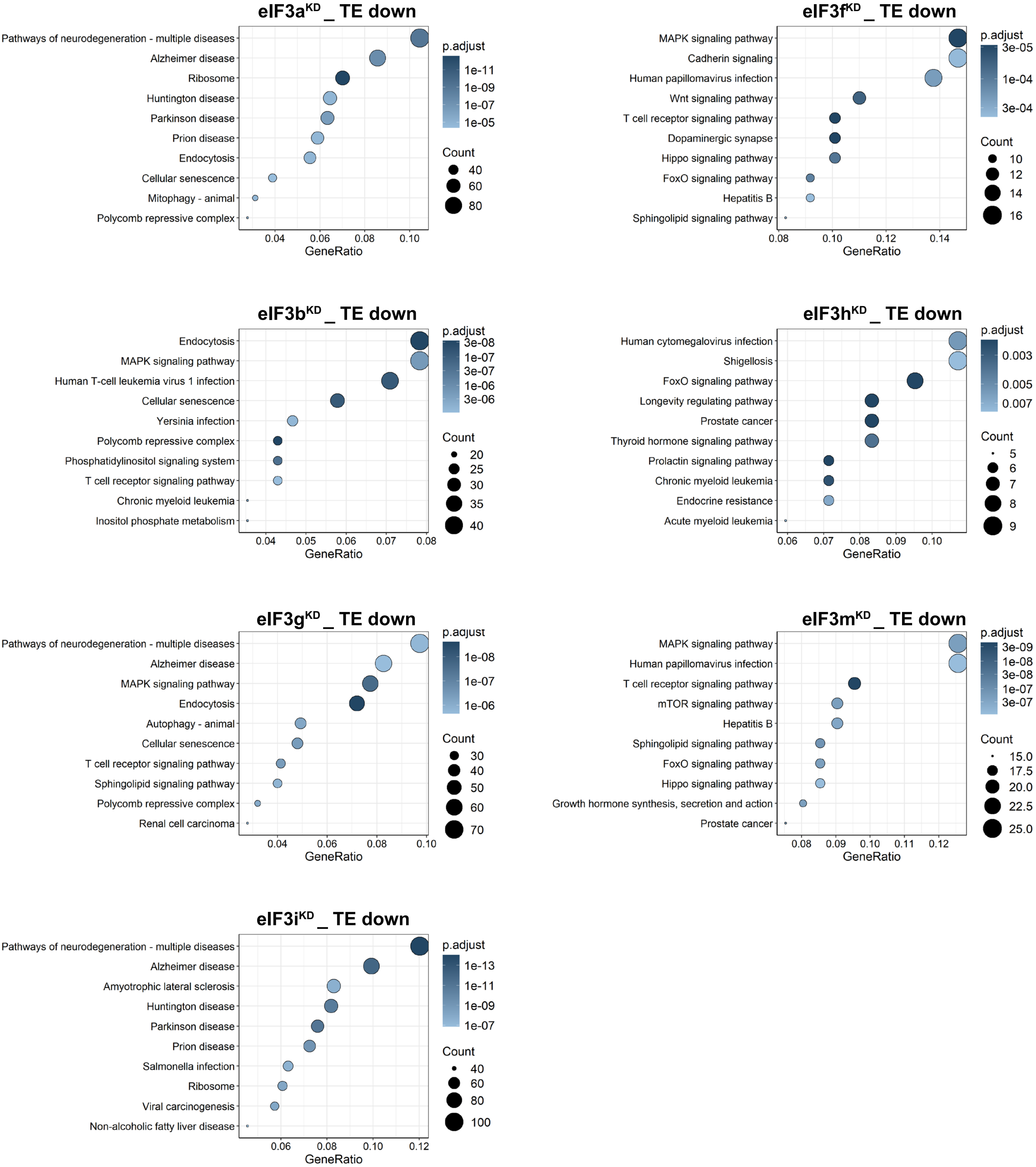


eIF3a$^{KD}$ _ TE down
Pathways of neurodegeneration - multiple diseases
Alzheimer disease
Ribosome
Huntington disease
Parkinson disease
Prion disease
Endocytosis
Cellular senescence
Mitophagy - animal
Polycomb repressive complex
0.04 0.06 0.08 0.10
GeneRatio
p.adjust
1e-11
1e-09
1e-07
1e-05
Count
40
60
80

eIF3f$^{KD}$ _ TE down
MAPK signaling pathway
Cadherin signaling
Human papillomavirus infection
Wnt signaling pathway
T cell receptor signaling pathway
Dopaminergic synapse
Hippo signaling pathway
FoxO signaling pathway
Hepatitis B
Sphingolipid signaling pathway
0.08 0.10 0.12 0.14
GeneRatio
p.adjust
3e-05
1e-04
3e-04
Count
10
12
14
16

eIF3b$^{KD}$ _ TE down
Endocytosis
MAPK signaling pathway
Human T-cell leukemia virus 1 infection
Cellular senescence
Yersinia infection
Polycomb repressive complex
Phosphatidylinositol signaling system
T cell receptor signaling pathway
Chronic myeloid leukemia
Inositol phosphate metabolism
0.04 0.05 0.06 0.07 0.08
GeneRatio
p.adjust
3e-08
1e-07
3e-07
1e-06
3e-06
Count
20
25
30
35
40

eIF3h$^{KD}$ _ TE down
Human cytomegalovirus infection
Shigellosis
FoxO signaling pathway
Longevity regulating pathway
Prostate cancer
Thyroid hormone signaling pathway
Prolactin signaling pathway
Chronic myeloid leukemia
Endocrine resistance
Acute myeloid leukemia
0.06 0.07 0.08 0.09 0.10
GeneRatio
p.adjust
0.003
0.005
0.007
Count
5
6
7
8
9

eIF3g$^{KD}$ _ TE down
Pathways of neurodegeneration - multiple diseases
Alzheimer disease
MAPK signaling pathway
Endocytosis
Autophagy - animal
Cellular senescence
T cell receptor signaling pathway
Sphingolipid signaling pathway
Polycomb repressive complex
Renal cell carcinoma
0.04 0.06 0.08 0.10
GeneRatio
p.adjust
1e-08
1e-07
1e-06
Count
30
40
50
60
70

eIF3m$^{KD}$ _ TE down
MAPK signaling pathway
Human papillomavirus infection
T cell receptor signaling pathway
mTOR signaling pathway
Hepatitis B
Sphingolipid signaling pathway
FoxO signaling pathway
Hippo signaling pathway
Growth hormone synthesis, secretion and action
Prostate cancer
0.08 0.09 0.10 0.11 0.12
GeneRatio
p.adjust
3e-09
1e-08
3e-08
1e-07
3e-07
Count
15.0
17.5
20.0
22.5
25.0

eIF3i$^{KD}$ _ TE down
Pathways of neurodegeneration - multiple diseases
Alzheimer disease
Amyotrophic lateral sclerosis
Huntington disease
Parkinson disease
Prion disease
Salmonella infection
Ribosome
Viral carcinogenesis
Non-alcoholic fatty liver disease
0.06 0.08 0.10 0.12
GeneRatio
p.adjust
1e-13
1e-11
1e-09
1e-07
Count
40
60
80
100

**Figure S2. The KEGG analysis of downregulated DTEGs in response to the depletion of the selected eIF3 subunits.**
The KEGG pathway enrichment analysis of downregulated DTEGs in the indicated knockdowns. Plots were created using clusterProfiler[2].

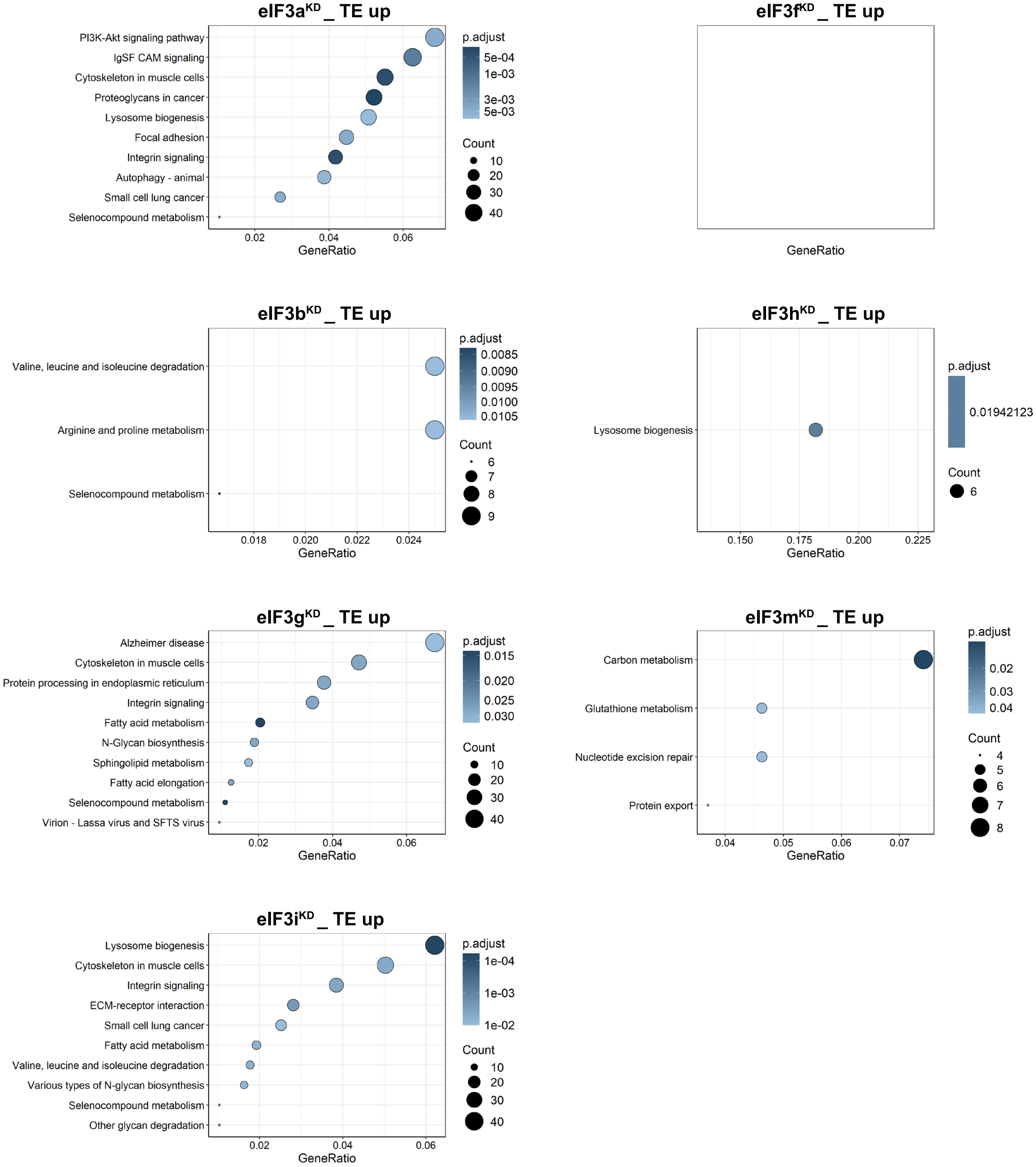


eIF3a$^{KD}$ _ TE up
PI3K-Akt signaling pathway
IgSF CAM signaling
Cytoskeleton in muscle cells
Proteoglycans in cancer
Lysosome biogenesis
Focal adhesion
Integrin signaling
Autophagy - animal
Small cell lung cancer
Selenocompound metabolism
0.02 0.04 0.06
GeneRatio
p.adjust
5e-04
1e-03
3e-03
5e-03
Count
10
20
30
40

eIF3f$^{KD}$ _ TE up
GeneRatio

eIF3b$^{KD}$ _ TE up
Valine, leucine and isoleucine degradation
Arginine and proline metabolism
Selenocompound metabolism
0.018 0.020 0.022 0.024
GeneRatio
p.adjust
0.0085
0.0090
0.0095
0.0100
0.0105
Count
6
7
8
9

eIF3h$^{KD}$ _ TE up
Lysosome biogenesis
0.150 0.175 0.200 0.225
GeneRatio
p.adjust
0.01942123
Count
6

eIF3g$^{KD}$ _ TE up
Alzheimer disease
Cytoskeleton in muscle cells
Protein processing in endoplasmic reticulum
Integrin signaling
Fatty acid metabolism
N-Glycan biosynthesis
Sphingolipid metabolism
Fatty acid elongation
Selenocompound metabolism
Virion - Lassa virus and SFTS virus
0.02 0.04 0.06
GeneRatio
p.adjust
0.015
0.020
0.025
0.030
Count
10
20
30
40

eIF3m$^{KD}$ _ TE up
Carbon metabolism
Glutathione metabolism
Nucleotide excision repair
Protein export
0.04 0.05 0.06 0.07
GeneRatio
p.adjust
0.02
0.03
0.04
Count
4
5
6
7
8

eIF3i$^{KD}$ _ TE up
Lysosome biogenesis
Cytoskeleton in muscle cells
Integrin signaling
ECM-receptor interaction
Small cell lung cancer
Fatty acid metabolism
Valine, leucine and isoleucine degradation
Various types of N-glycan biosynthesis
Selenocompound metabolism
Other glycan degradation
0.02 0.04 0.06
GeneRatio
p.adjust
1e-04
1e-03
1e-02
Count
10
20
30
40

**Figure S3. The KEGG analysis of upregulated DTEGs in response to the depletion of the selected eIF3 subunits.**
The KEGG pathway enrichment analysis of upregulated DTEGs in the indicated knockdowns. Plots were created using clusterProfiler[2].

**a**

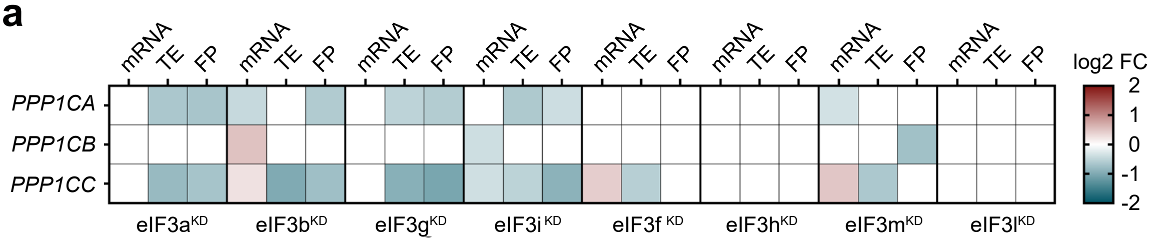

mRNA TE FP mRNA TE FP mRNA TE FP mRNA TE FP mRNA TE FP mRNA TE FP mRNA TE FP mRNA TE FP
PPP1CA
PPP1CB
PPP1CC
$eIF3a^{KD}$
$eIF3b^{KD}$
$eIF3g^{KD}$
$eIF3i^{KD}$
$eIF3f^{KD}$
$eIF3h^{KD}$
$eIF3m^{KD}$
$eIF3l^{KD}$
log2 FC
2
1
0
-1
-2


**b**

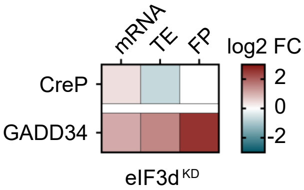

mRNA TE FP
CreP
GADD34
$eIF3d^{KD}$
log2 FC
2
0
-2

**Figure S4. Heatmaps showing the log2 fold-change values of selected proteins from differential expression analysis of FP, TE and mRNA in the indicated eIF3 knockdowns.**

(A) A heatmap showing the $\log_2$ fold-change values of PP1α (*PPP1CA*), PP1β (*PPP1CB*), and PP1γ (*PPP1CC*) from differential expression analysis of FP, TE and mRNA in indicated knockdowns. Negative values indicating a significant downregulation are in shades of blue, while positive values showing significant upregulation are in shades of orange. White = not significant p-adjusted value.

(B) A heatmap showing the $\log_2$ fold-change values of CreP and GADD34 from differential expression analysis of FP, TE and mRNA in $eIF3d^{KD}$ from our previous study[3]. Negative values indicating a significant downregulation are in shades of blue, while positive values showing significant upregulation are in shades of orange. White = not significant p-adjusted value.

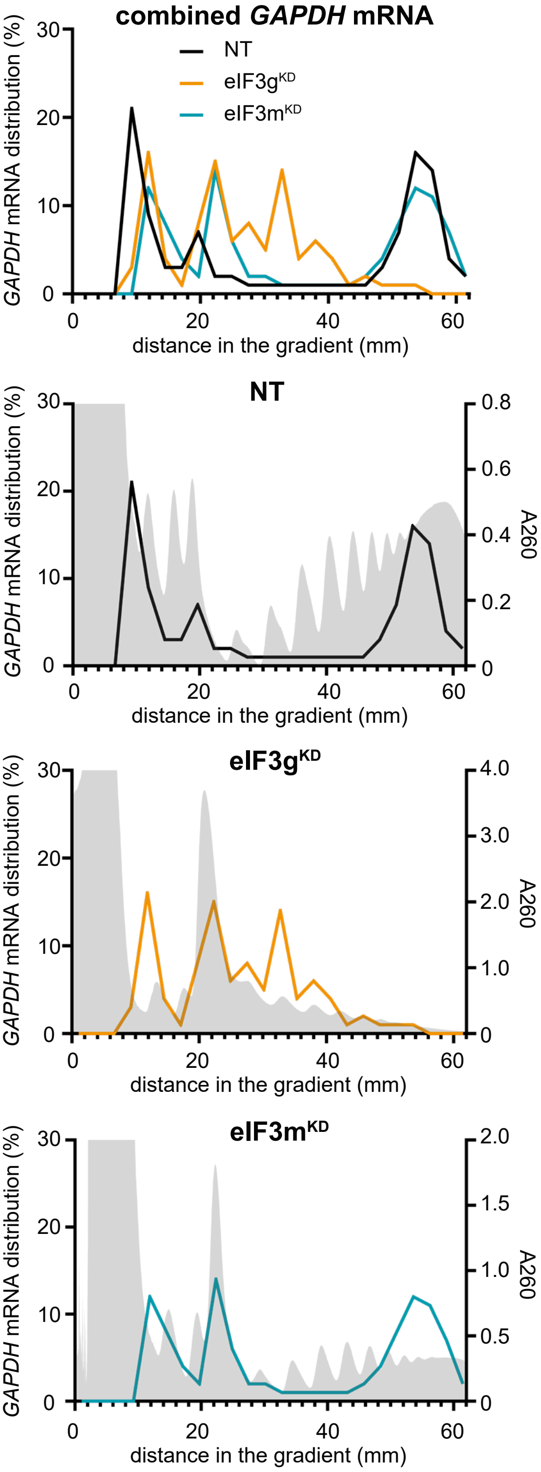

combined *GAPDH* mRNA
NT
eIF3g$^{KD}$
eIF3m$^{KD}$
*GAPDH* mRNA distribution (%)
30
20
10
0
0 20 40 60
distance in the gradient (mm)
NT
*GAPDH* mRNA distribution (%)
30
20
10
0
0.8
0.6
0.4
0.2
0
A260
0 20 40 60
distance in the gradient (mm)
eIF3g$^{KD}$
*GAPDH* mRNA distribution (%)
30
20
10
0
4.0
3.0
2.0
1.0
0
A260
0 20 40 60
distance in the gradient (mm)
eIF3m$^{KD}$
*GAPDH* mRNA distribution (%)
30
20
10
0
2.0
1.5
1.0
0.5
0
A260
0 20 40 60
distance in the gradient (mm)

**Figure S5. Polysomal distribution of *GAPDH* mRNA in the selected KDs.**
Polysome profiles obtained by monitoring absorbance at 260 nm across 20–60% sucrose gradients are indicated by the grey area. Polysomal distribution of the *GAPDH* mRNA in NT, $eIF3g^{KD}$ and $eIF3m^{KD}$ measured by qPCR is indicated by the solid line. RNA was isolated from sucrose gradient fractions; each fraction was spiked with yeast RPL41 mRNA for normalization purposes (see methods for details). Representative data from one experiment are shown. Experiment was repeated three times with similar results.

### SUPPLEMENTARY TABLES

#### Supplementary Table S1. Genestrings

| Name | 5'to 3' sequence |
| --- | --- |
| ATF4_5UTR_RLuc | TAATACGACTCACTATAGGCTAGCCACCATTTC<br>TACTTTGCCCGCCCACAGATGTAGTTTTCTCTG<br>CGCGTGTGCGTTTTCCCTCCTCCCCGCCCTCA<br>GGGTCCACGGCCACCATGGCGTATTAGGGGC<br>AGCAGTGCCTGCGGCAGCATTGGCCTTTGCAG<br>CGGCGGCAGCAGCACCAGGCTCTGCAGCGGC<br>AACCCCCAGCGGCTTAAGCCATGGCGCTTCTC<br>ACGGCATTCAGCAGCAGCGTTGCTGTAACCGA<br>CAAAGACACCTTCGAATTAAGCACATTCCTCGA<br>TTCCAGCAAAGCACCGCAACATGACCGAAATG<br>AGCTTCCTGAGCAGCGAGGTGTTGGTGGGGG<br>ACTTGATGTCCCCCTTCGACCAGTCGGGTTTG<br>GGGGCTGAAGCTTCCAAGGTGTACGACCCCG<br>AGCAACGCAAACGCATGATCACTGGGCCTCAG<br>TGGTGGGCTCGCTGCAAGCAAATGAACGTGCT<br>GGACTCCTTCATCAACTACTATGATTCCGAGAA<br>GCACGCCGAGAACGCCGTGATTTTTCTGCATG<br>GTAACGCTGCCTCCAGCTACCTGTGGAGGCAC<br>GTCGTGCCTCACATCGAGCCCGT |
| CreP_5UTR_wt_RLuc | CTTAATACGACTCACTATAGGCTAGCCACCATT<br>TTGGGCTTCGCTTCCACCGCACCAGCCGGCCT<br>ACCCAGTCCTTCCGGTATCGCGTTGCTCAGGG<br>GCTTTTCAACCCTCTGTCAGTCGGAAAACCATC<br>GCCGAGGCCGTGGGGGGACTCCTATCCATGG<br>TGTTGAAGCGTCGAGCCGACTAGGGAACCTCC<br>TTCCCCGCCAGGATGGAAGTCGCATCAGTCGC<br>CGCCTATTGCGCGGGCTGTTCTTCCCTGTGTT<br>CTGCCGCCCGCTGCCGCATTCGCTGCCCTCTG<br>TGGCTTTTCTGCTGGCTCGAAGATCGGCCTGG<br>AGCAGCGACGCCACCGCTGGGCAAGGCCGAG<br>ACTCTGTAGGCTTCCTCCGAATCCCGTCGACC<br>TCCAGCCGCTGAGCGCCGCGGCCCTACCTGA<br>GAGACTGTCAAGAAAAAGGAGATGGCTTCCAA<br>GGTGTACGACCCCGAGCAACGCAAACGCATG<br>ATCACTGGGCCTCAGTGGTGGGCTCGCTGCAA<br>GCAAATGAACGTGCTGGACTCCTTCATCAACT<br>ACTATGATTCCGAGAAGCACGCCGAGAACGCC<br>GTGATTTTTCTGCATGGTAACGCTGCCTCCAG<br>CTACCTGTGGAGGCACGTCGTGCCTCACATCG<br>AGCCCGTGGC |

| | |
| --- | --- |
| CreP_5UTR_3mut_RLuc | CTTAATACGACTCACTATAGGCTAGCCACCATT<br>TTGGGCTTCGCTTCCACCGCACCAGCCGGCCT<br>ACCCAGTCCTTCCGGTATCGCGTTGCTCAGGG<br>GCTTTTCAACCCTCTGTCAGTCGGAAAACCATC<br>GCCGAGGCCGTGGGGGGACTCCTATCCATGG<br>AGCAAAAGTCTCGAGCCGA<br>CTAGGGTCACGCTCTCATCGCCAGGATGGAAG<br>TCGCATCAGTCGCCGCCTATTGCGCGGGCTGT<br>TCTTCCCTGTGTTCTGCCGCCCGCTGCCGCAT<br>TCGCTGCCCTCTGTGGCTTTTCTGCTGGCTCG<br>AAGATCGGCCTGGAGCAGCGACGCCACCGCT<br>GGGCAAGGCCGAGATTCGGTAGAAGTAGCTT<br>GCATCCCGTCGACCTCCAGCCGCTGAGCGCC<br>GCGGCCCTACCTGAGAGACTGTCAAGAAAAAG<br>GAGATGGCTTCCAAGGTGTACGACCCCGAGCA<br>ACGCAAACGCATGATCACTGGGCCTCAGTGGT<br>GGGCTCGCTGCAAGCAAATGAACGTGCTGGA<br>CTCCTTCATCAACTACTATGATTCCGAGAAGCA<br>CGCCGAGAACGCCGTGATTTTTCTGCATGGTA<br>ACGCTGCCTCCAGCTACCTGTGGAGGCACGTC<br>GTGCCTCACATCGAGCCCGTGGC |
| CreP_5UTR_uORFmut_RLuc | CTTAATACGACTCACTATAGGCTAGCCACCATT<br>TTGGGCTTCGCTTCCACCGCACCAGCCGGCCT<br>ACCCAGTCCTTCCGGTATCGCGTTGCTCAGGG<br>GCTTTTCAACCCTCTGTCAGTCGGAAAACCATC<br>GCCGAGGCCGTGGGGGGACTCCTATCCAGGG<br>TGTTGAAGCGTCGAGCCGACTAGGGAACCTCC<br>TTCCCCGCCAGGAGGGAAGTCGCATCAGTCG<br>CCGCCTATTGCGCGGGCTGTTCTTCCCTGTGT<br>TCTGCCGCCCGCTGCCGCATTCGCTGCCCTCT<br>GTGGCTTTTCTGCTGGCTCGAAGATCGGCCTG<br>GAGCAGCGACGCCACCGCTGGGCAAGGCCGA<br>GACTCTGTAGGCTTCCTCCGAATCCCGTCGAC<br>CTCCAGCCGCTGAGCGCCGCGGCCCTACCTG<br>AGAGACTGTCAAGAAAAAGGAGATGGCTTCCA<br>AGGTGTACGACCCCGAGCAACGCAAACGCAT<br>GATCACTGGGCCTCAGTGGTGGGCTCGCTGC<br>AAGCAAATGAACGTGCTGGACTCCTTCATCAA<br>CTACTATGATTCCGAGAAGCACGCCGAGAACG<br>CCGTGATTTTTCTGCATGGTAACGCTGCCTCCA<br>GCTACCTGTGGAGGCACGTCGTGCCTCACATC<br>GAGCCCGTGGC |
| GADD34_5UTR_wt_RLuc | CTTAATACGACTCACTATAGGCTAGCCACCGC<br>TCTTATCGGTTCCCATCCCAGTTGTTGATCTTA<br>TGCAAGACGCTGCACGACCCCGCGCCCGCTT<br>GTCGCCACGGCACTTGAGGCAGCCGGAGATA |

| | |
| --- | --- |
| | CTCTGAGTTACTCGGAGCCCGACGCCTGAGG<br>GTGAGATGAACGCGCTGGCCTCCCTAACCGTC<br>CGGACCTGTGATCGCTTCTGGCAGACCGAACC<br>GGCGCTCCTGCCCCCGGGGTGACGCGCAGCT<br>CCCAGCCGCCCAGACACATGGCTTCCAAGGT<br>GTACGACCCCGAGCAACGCAAACGCATGATCA<br>CTGGGCCTCAGTGGTGGGCTCGCTGCAAGCA<br>AATGAACGTGCTGGACTCCTTCATCAACTACTA<br>TGATTCCGAGAAGCACGCCGAGAACGCCGTG<br>ATTTTTCTGCATGGTAACGCTGCCTCCAGCTAC<br>CTGTGGAGGCACGTCGTGCCTCACATCGAGC<br>CCGTGGC |
| GADD34_5UTR_3mut_RLuc | CTTAATACGACTCACTATAGGCTAGCCACCGC<br>TCTTATCGGTTCCCATCCCAGTTGTTGATCTTA<br>TGCAAGACGCTGCACGACCCCGCGCCCGTCT<br>GTCTCACCGTCAATCGAGGCAGCCGGAGTACA<br>TCTGAGTTATCCTTGACCCGACGCCTGAGGGT<br>GAGATGAACGCGCTGGCTCCACTCAACGTACT<br>GACTCGTGATCGCTTCTGGCAGACCGAACCGG<br>CGCTCCTGCCCCCGGGGTGACGCGCAGCTCC<br>CAGCCGCCCAGACACATGGCTTCCAAGGTGTA<br>CGACCCCGAGCAACGCAAACGCATGATCACTG<br>GGCCTCAGTGGTGGGCTCGCTGCAAGCAAAT<br>GAACGTGCTGGACTCCTTCATCAACTACTATGA<br>TTCCGAGAAGCACGCCGAGAACGCCGTGATTT<br>TTCTGCATGGTAACGCTGCCTCCAGCTACCTG<br>TGGAGGCACGTCGTGCCTCACATCGAGCCCG<br>TGGC |
| GADD34_5UTR_uORFmut_RLuc | CTTAATACGACTCACTATAGGCTAGCCACCGC<br>TCTTATCGGTTCCCATCCCAGTTGTTGATCTTA<br>GGCAAGACGCTGCACGACCCCGCGCCCGCTT<br>GTCGCCACGGCACTTGAGGCAGCCGGAGATA<br>CTCTGAGTTACTCGGAGCCCGACGCCTGAGG<br>GTGAGAGGAACGCGCTGGCCTCCCTAACCGT<br>CCGGACCTGTGATCGCTTCTGGCAGACCGAAC<br>CGGCGCTCCTGCCCCCGGGGTGACGCGCAGC<br>TCCCAGCCGCCCAGACACATGGCTTCCAAGGT<br>GTACGACCCCGAGCAACGCAAACGCATGATCA<br>CTGGGCCTCAGTGGTGGGCTCGCTGCAAGCA<br>AATGAACGTGCTGGACTCCTTCATCAACTACTA<br>TGATTCCGAGAAGCACGCCGAGAACGCCGTG<br>ATTTTTCTGCATGGTAACGCTGCCTCCAGCTAC<br>CTGTGGAGGCACGTCGTGCCTCACATCGAGC<br>CCGTGGC |

#### Supplementary Table S2. siRNA

| ON-TARGETplus siRNA DHARMACON | cat # |
| --- | --- |
| eIF3a | L-019534-00 |
| eIF3b | L-019196-00 |
| eIF3d | L-017556-00 |
| eIF3f | L-019535-00 |
| eIF3g | L-019533-00 |
| eIF3h | L-003883-00 |
| eIF3i | L-019531-00 |
| eIF3l | L-020949-01 |
| eIF3m | L-016219-01 |
| Non-targeting | D-001810-03 |

#### Supplementary Table S3. 3’ Biotinylated (BITEG) rRNA depletion oligos used in the study.

| Name | 5ˈto 3ˈ sequence | Percentage in the pool |
| --- | --- | --- |
| AH-h18S-2 | GGTTTTGATCTGATAAATGCACGCATCCCCCCCG | 26 |
| AH-h18S-3 | TGCGATCGGCCCGAGGTTATCTAGAGTCACCAAAGCC | 7 |
| AH-h28S-7 | AGACGGGCCGGTGGTGCGCCCTCGGCGGACTGGAGAGGCCTCGGGATCCCACCTCGGCCG | 7 |
| AH-h28S-12 | CAAACCCTTGTGTCGAGGGCTGACTTTCAATAGATCGCAGCGAGG | 18 |
| AH-h5.8S-13 | AAGCGACGCTCAGACAGGCGTAGCCCCGGGAGGA | 7 |
| AH-h-sub-3-R | ATTCCATTATTCCTAGCTGCGGTATCCAGGCGGCTC | 7 |
| AH-h-sub-4-R | GGGCCTCGATCAGAAGGACTTGGGCCCCCCACGA | 7 |
| AH-h-sub-5-R | TCGCTCCCTCGGCCCCGGGATTCGGCGAGTGC | 7 |
| AH-h-sub-7-R | CGCGCCGTGGGAGGGGTGGCCCGGCCCC | 7 |
| AH-h-sub-12-R | GCGGGGGACCGGCTATCCGAGGCCAACCGAGGCTC | 7 |

#### Supplementary Table S4. Antibodies

| Antibody | Source |
| --- | --- |
| ATF4 | cell signaling # 11815S |
| CreP | proteintech # 83016-6-RR |
| eIF2α | cell signaling # 5324S |
| p-eIF2α | cell signaling # 9721S |
| eIF3a | sigma # HPA038315 |
| eIF3b | ThermoScientific # PA523278 |
| eIF3f | sigma # HPA049250 |
| eIF3g | sigma # HPA041997 |
| eIF3h | cell signaling # 3413S |
| eIF3i | sigma # HPA029939 |
| eIF3l | bethyl # A304-753A-M |
| eIF3m | sigma # HPA031063 |
| GADD34 | cell signaling # 41222S |
| GAPDH | ThermoScientific # PA1987 |

#### Supplementary Table S5. qPCR primers used in the study

| Name | 5ˈto 3ˈ sequence |
| --- | --- |
| ALAS1_fwd | CCACTGGAAGAGCTGTGTGATGTG |
| ALAS1_rev | GCGATGTACCCTCCAACACAACC |
| ATF4_fwd | AAACCTTACGATCCTCCTGGAG |
| ATF4_rev | TGGCTGCTGTCTTGTTTTGC |
| CreP_fwd | CTGCTGCTGGAGACATTCCTG |
| CreP_rev | TAGATGGACAGCCCTCAGAAG |
| eIF3a_fwd | TAAGAAACCAGCTGACAGC |
| eIF3a_rev | CTTTCTCTTGCAGTATATGAGC |
| eIF3b_fwd | TGTGAAAGGTACCTGGTGAC |
| eIF3b_rev | AATAGGCCAATGGGCTGAG |
| eIF3d_fwd | CCAACCCAAACCCGTTTGTG |
| eIF3d_rev | TCTTCAGCTCCGTGGCAATG |
| eIF3f_fwd | ACGAGTACTACAGCCGAGAG |
| eIF3f_rev | TGCTGCAAGTCACTTGAGAG |
| eIF3g_fwd | TCGGGAACTCAGAGTTTGAC |
| eIF3g_rev | TCTCCTTCTCGCCAGTAGAC |
| eIF3h_fwd | GCTGACTTTGATGAAGTCCA |

| | |
|---|---|
| eIF3h_rev | ATGTGGACTGATACCAGCC |
| eIF3i_fwd | CATCATGTTCTCCACGGAC |
| eIF3i_rev | CATTGTTGTCAATCTGGCTC |
| eIF3l_fwd | ATTGCCCTCACGATGTACCC |
| eIF3l_rev | CTGCGGATGGTTGAAAGCTG |
| eIF3m_fwd | AAGAAGATCAGGCTGCTGAG |
| eIF3m_rev | GTCCACCTTCCGAGTTCTC |
| Fluc_fwd | GCCCACATTGAGGTGGACATC |
| Fluc_rev | CAGCACTGGCATGAAGAACTG |
| GADD34_fwd | CCTCTACTTCTGCCTTGTCTC |
| GADD34_rev | ATCCTCCGTGGCTTGATTCTC |
| GAPDH_fwd | ACAACTTTGGTATCGTGGAAGG |
| GAPDH_rev | GCCATCACGCCACAGTTTC |
| NONO_fwd | CCGAGGAGATACCAGTCGGT |
| NONO_rev | TTTTGCACCCTCAACTTCGATTG |
| RLuc_fwd | CCTGGAGCCATTCAAGGAGAAG |
| RLuc_rev | GCGTTGTAGTTGCGGACAATC |
| RPL41a_fwd (SPIKE) | CGAAATGAGAGCCAAGTGG |
| RPL41a_rev (SPIKE) | ATGCAATTTAGATCCATTATGAGG |

### SUPPLEMENTARY REFERENCES


1. Lauria, F. *et al.* riboWaltz: Optimization of ribosome P-site positioning in ribosome profiling data. *PLoS Comput. Biol.* **14**, (2018).

2. Yu, G., Wang, L. G., Han, Y. & He, Q. Y. ClusterProfiler: An R package for comparing biological themes among gene clusters. *OMICS* **16**, 284–287 (2012).

3. Herrmannová, A. *et al.* Perturbations in eIF3 subunit stoichiometry alter expression of ribosomal proteins and key components of the MAPK signaling pathways. *Elife* **13**, (2024).
